# Economic impact of single and multiple respiratory, systemic, and enteric pathogens in wean to market pigs originating from high health sow herds

**DOI:** 10.64898/2026.12.22.774258

**Authors:** Roy Edler, Amanda Sponheim, Karyn Havas, Joel Nerem, Lance Mulberry, Aaron Kavan, Fernando L. Leite

## Abstract

Wean-to-market pig farms are recurrently exposed to multiple pathogens, yet the extent to which co-occurring pathogens affect production performance and their economic losses remains poorly quantified. We studied 200 wean to market groups from seven U.S. states to estimate the association between single and multiple pathogen detection and production performance, cost per head, and annual U.S. wean-to-market pig disease costs. We examined porcine reproductive and respiratory syndrome virus (PRRSV), porcine circovirus type 2 (PCV2), *Salmonella enterica*, *Lawsonia intracellularis*, *Mycoplasma hyopneumoniae*, porcine epidemic diarrhea virus (PEDV), and influenza A virus (IAV). We evaluated the impact of pathogens on mortality, percentage of top carcasses, average daily weight gain (ADG), feed conversion, and average carcass weight using linear mixed models. The detection of wild-type PRRSV increased mortality by 1.13 percentage points, a relative increase of 20.63%, and a reduction of 1.07 percentage points (-1.15%) in the percentage of top carcasses, a reduction of 0.025 kg/day [0.055 lb/day] (-3.06%) in ADG, and a reduction of 1.22 kg [2.69 lb] (-1.21%) in average carcass weight. IAV was associated with an increase of 1.03-percentage-point (+20.29%) increase in mortality, a 0.031 kg/day [0.068 lb/day] (-3.67%) reduction in ADG and a 2.12 kg [4.68 lb] (-2.09%) reduction in average carcass weight. The highest single pathogen cost was observed in groups with multiple PRRSV wild-type strains at an average of $9.80/pig (compared to $4.56/pig of overall PRRSV detection), followed by IAV with an average of $5.06/pig (range: $1.91 - $11.83/pig). IAV and PRRSV co-infection was associated with an average cost of $11.33/pig (range $6.55 - $19.02/pig). *Salmonella* detection was associated with worse feed conversion in groups with PRRSV with an increase of 0.100 (+3.91%) and cost of $6.82/pig (range $2.96 - $11.49/pig). PCV2 and PRRSV had increased mortality, with an average cost of $7.14/pig (range: $1.77 to $20.53/pig). The estimated average annual national cost for the U.S. growing pig population was $315 million for PRRSV (range: $135 - $814 million), $555 million for IAV (range: $208 million - $1.3 billion/year), $694 million for IAV and PRRSV co-infection (range: $401 million - $1.2 billion/year), $355 million (range: $88 million - 1.0 billion/year) for PCV2 and PRRSV co-infection and $287 million (range: $124 million - $483 million/year) for PRRSV and *Salmonella* co-infection. This study identified significant production and economic losses associated with single and co-occurring pathogens and provides a foundation for evaluating strategies aimed at reducing the production and economic burden of swine disease associated with multiple pathogens.

**Highlights:**

- Nearly all (93%) of wean-to-market groups were found to have more than one pathogen.
- PRRSV cost varied by wild type strain and number of wild type strains detected.
- IAV and PRRSV costs $694 M/year ($401 M-$1.2 B/year), $11.33/pig ($6.55 - $19.02).
- *Salmonella* increased costs in PRRSV-positive groups from $4.56/pig to $6.82/pig.
- PCV2 and PRRSV co-detection groups had higher mortality and cost of $7.14/pig.

## 1. Introduction

Swine production depends on productivity and health to remain sustainable and deliver a return on investment, both of which costly swine diseases negatively affect. Many studies on disease costs have focused on single pathogens, particularly on porcine reproductive and respiratory syndrome virus (PRRSV) (Holtkamp et al., 2013; Magalhães et al., 2025; Malcher et al., 2024; Nathues et al., 2017; Osemeke et al., 2025; Renken et al., 2021; Valdes-Donoso et al., 2018). Recently, wean-to-finish studies have emerged and shown the impact of endemic pathogens during the growing-pig phase on production performance (Cezar et al., 2025; Dion et al., 2026). The greatest impact on growing pig costs is often noted when performance targets are not met, as evidenced, for instance, by reduced average daily gain, increased mortality, or reduced carcass weight in market-age pigs (Dion et al., 2026; Holtkamp et al., 2013; Nathues et al., 2017; Osemeke et al., 2025).

PRRS is an economically significant disease for North America’s commercial swine production because virulent strains cause severe disease and are widespread on growing-pig farms (Dion et al., 2026; VanderWaal et al., 2025; Yim-im et al., 2023). The annual cost of PRRSV from 2016 to 2020 was estimated at $1.2 billion, of which $819.41 million was attributed to growing pigs (Osemeke et al., 2025). In Asia, outbreaks of highly pathogenic PRRSV in finishing herds have reduced margins by increasing feed conversion by 0.12 and delaying marketing age by up to 10 days (Zhang et al., 2022). Whilst PRRSV is most strongly associated with mortality (Moura et al., 2021), evidence suggests it also affects feed conversion in growing pigs (Helm et al., 2020; Schweer et al., 2017). More importantly, the consequences of PRRSV together with other common pathogens and the resulting production and economic impacts remain largely unrecognized.

Although evidence exists of the interaction of multiple pathogens, including those among respiratory and enteric pathogens in swine (Beloeil et al., 2004; Cezar et al., 2025; Leite et al., 2019; Valeris-Chacin et al., 2021), most studies limit their scope to focus on one pathogen or to evaluate pathogens within those of a singular system such as the respiratory tract in pigs (Boeters et al., 2023; Dorr et al., 2007; Opriessnig et al., 2011). Studies have yet to examine the cost per pig or the national annual cost of common respiratory, systemic, and enteric pathogens in the U.S., which include IAV, PCV2, *Salmonella*, *Lawsonia*, *Mycoplasma hyopneumoniae,* PEDV, and PRRSV, in a single analysis. Because these pathogens often occur concomitantly in the field, assessing them together, not separately, is essential to evaluate their true consequences. We conducted a study to fill this gap by estimating impacts on five commonly used growing-pig production metrics and calculating disease costs. We quantified the cost of single and multiple pathogen detection with measures of average daily gain, feed conversion, percent mortality, percent top carcasses, and average carcass weight in growing pigs sourced from high-health sow farms. We selected high health sow farms to more precisely evaluate these pathogen effects on growing pig populations and to limit the potential influence of sow farm pathogen status. This study identified significant pathogen combinations affecting the wean to market pig populations. It demonstrated per-head costs and estimated national annual costs associated with individual pathogens and pathogen co-infections.

## 2. Material and Methods

The study population consisted of 200 wean to market groups on 153 farms located in seven states (IL, IN, IA, MI, MN, SD, and WI) (Figure 1). All pigs in enrolled groups came from 38 selected sow farms negative for four endemic pathogens: PRRSV, PEDV, IAV, and *Mycoplasma hyopneumoniae*. Sow farm pathogen-free status was verified through monthly sampling and monitoring of diagnostic results from these sites. The selected sow farms also showed no evidence of disease due to systemic pathogenic bacteria such as *Streptococcus suis*, *Glaesserella parasuis*, *Mycoplasma hyorhinis*, *Actinobacillus suis*, and *Mycoplasma hyosynoviae*. This latter characterization was presumptive based on the sow farm’s diagnostic and clinical history, gilt source, and limited antibiotic use.

**Figure 1.**
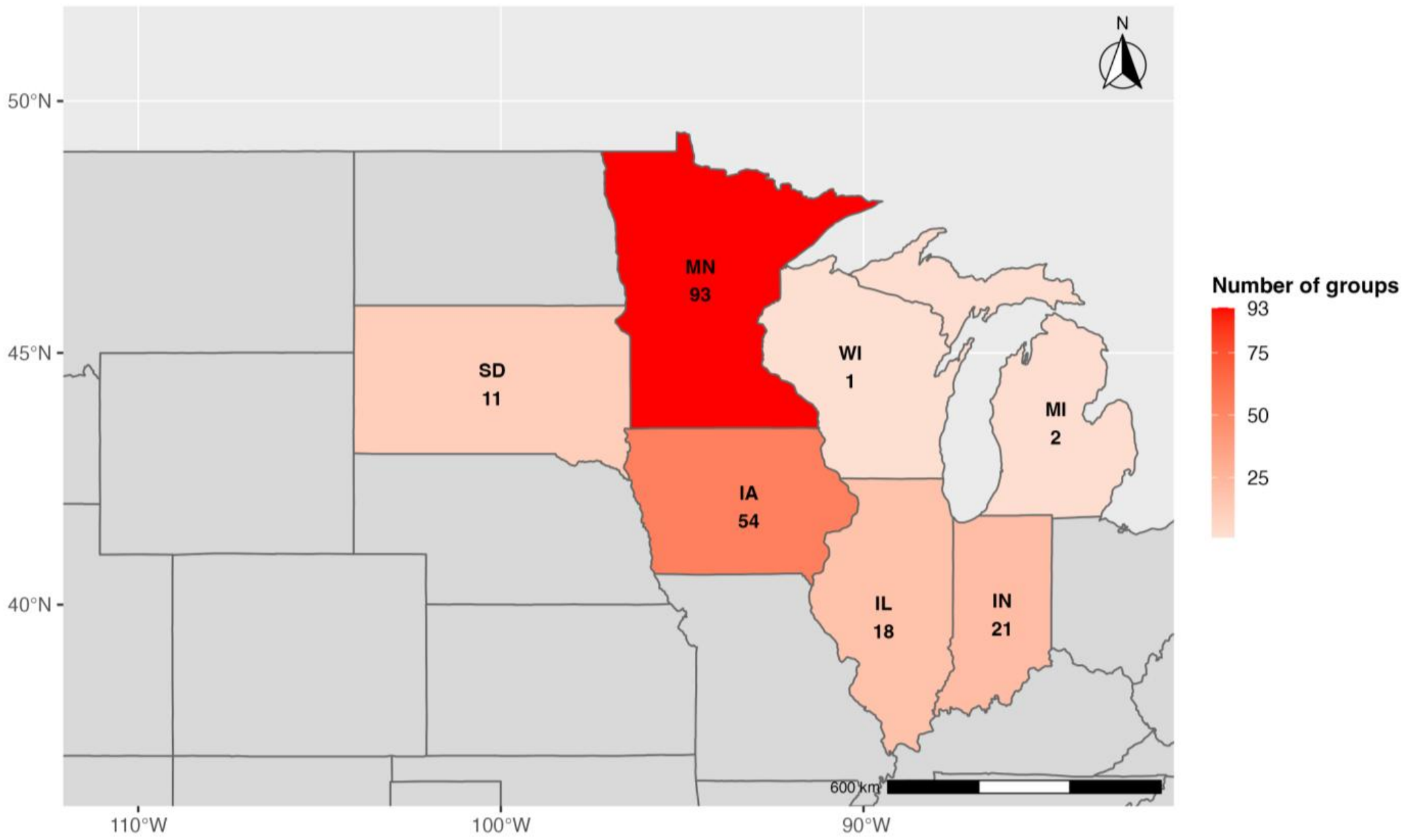
Spatial distribution of the 200 enrolled wean-to-market pig groups located in seven U.S. states.

### 2.1. Sample Size

The sample size was calculated to detect a 1% absolute difference in mortality between infected and non-infected sites due to disease with 95% confidence and 80% power, assuming a mortality standard deviation of 1.7%. Based on this calculation, a minimum enrollment of 45 infected and 45 non-infected was needed. We initially enrolled 100 groups, consisting of 81 wean-to-market farms, from which pigs were sourced from 26 sow farms. We enrolled an additional 100 groups, consisting of 86 wean-to-market farms, from which pigs were sourced from 29 sow farms, because the first 100 groups did not meet the minimum sample size. Due to budgetary limitations, we evaluated PCV2, *Salmonella enterica*, and *Lawsonia intracellularis* only in the first 100 groups.

The sample size (*n*) required to demonstrate freedom from disease within individual barns was estimated using the EpiTools 1-stage freedom analysis platform (Sergeant, 2018). For each pathogen, *n* was calculated to achieve a population-level sensitivity *Se_p_* at a design expected prevalence *P\** (Tables 1 and 2), along with diagnostic sensitivity *Se_u_* and specificity *Sp_u_*, for each assay. For serum-based ELISAs with *Sp_u_* < 100%, sample sizes and cut-points were adjusted using the FreeCalc tool (Cameron and Baldock, 1998) (Table 2). Under this sampling protocol, a group was considered positive if one sample was positive for PRRSV, PCV2, IAV, *Lawsonia intracellularis,* and *Salmonella enterica*, and if more than 2 samples were positive for *Mycoplasma hyopneumoniae* and PEDV (Table 3).

**Table 1.** The group-level sample size to determine freedom from disease based on diagnostic sensitivity, specificity, and expected prevalence for each pathogen evaluated in wean to market groups of pigs.

| **Pathogen assay** | **Sample type** | **Diagnostic sensitivity** | **Diagnostic specificity** | **Expected prevalence** | ***n* of samples per barn** | **Probability of detection** | **Reference** |
|---|---|---|---|---|---|---|---|
| PRRSV rt-qPCR | Oral fluid | 0.95 | 0.99 | 0.5 | 4 (36 pen), 7 (37-79 pen barn), 9 (80 pen)* | 92.4% for 36-pen barns; 99.7% for 80-pen barns | (Rotolo et al., 2017) |
| PCV2 qPCR | Oral fluid | 0.95 | 0.99 | 0.5 | 4 (36 pen), 7 (37-79 pen barn), 9 (80 pen)* | 92.4% for 36-pen barns; 99.7% for 80-pen barns | (Henriques et al., 2018; Prickett et al., 2011; Rotolo et al., 2017; Wang et al., 2019) |
| *Lawsonia intracellularis* qPCR (0.3 g of feces per extraction)(Cezar et al., 2025) | Pooled feces | 0.88 | 0.99 | 0.3 | 6 | 84.1% | (Cezar et al., 2025; Nathues et al., 2009) |
| *Salmonella enterica* enriched culture (25 g and culture method 2 from Love and Rostagno (2008)) | Pooled feces | 0.96 | 0.99 | 0.3 | 6 | 87% | (Arnold and Cook, 2009; Love and Rostagno, 2008) |

\*Nine samples were collected from groups of pigs housed in barns with ≥ 80 pens; in ≤36-pen barns, four samples were collected; and seven samples were collected from barns with 37 to 79 pens, following fixed spatial sampling protocols.

**Table 2.**
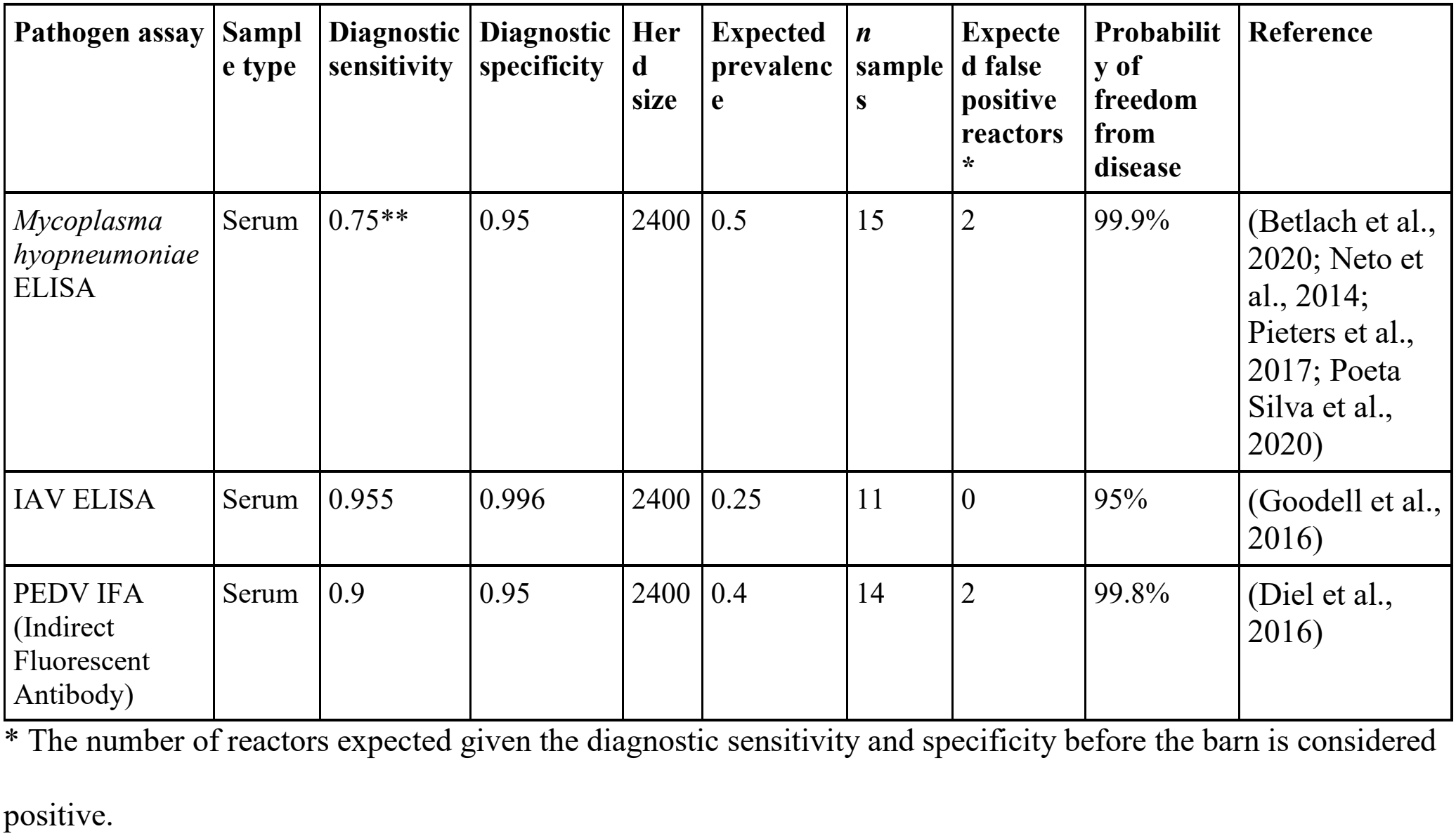
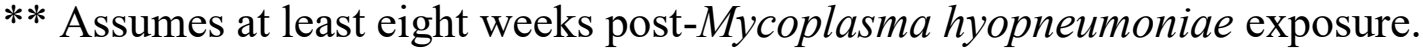
Confidence in disease freedom using serologic testing based on diagnostic sensitivity, specificity, and expected prevalence and assay validity values in wean to market groups of pigs.

**Table 3.** Criteria for determining group positive status based on laboratory results.

| **Pathogen, test, and sample type** | **Positive criteria** |
|---|---|
| PRRSV, rt-qPCR, oral fluid | PCR positive with Ct <= 37 and successful ORF5 sequencing of wild-type virus |
| *Salmonella enterica*, culture, pooled pen fecal sample | ≥1 successful culture |
| *Lawsonia intracellularis,* qPCR, pooled pen fecal sample | ≥1 positive sample with Ct value <=35 |
| PCV2, qPCR, oral fluid | ≥1 positive sample with Ct value <=37 |
| IAV, ELISA, serum | ≥1 positive sample, ELISA positive < 0.6, negative>=0.6 |
| *Mycoplasma hyopneumoniae,* ELISA, serum | > 2 positive or suspect samples*, ELISA positive > 0.4, 0.3<=suspect<=0.4, negative <0.3 |
| PEDV, IFA, serum | > 2 positive samples*, IFA positive >=40, negative <40 |

\* Cut-point number of positives due to expected false positive rate associated with imperfect diagnostic specificity.

### 2.2. Wean to Market Farm Enrollment and Sampling Procedure

Every eight weeks between February 2024 and April 2026, we randomly selected 15 to 18 cohorts of weaned pigs to maximize representation across the available high-health sow farms, weighting the number of cohorts from each of the seven states by the percentage of weaned cohorts available. Sampling was conducted at two time points during the growing period to enhance detection of circulating pathogens: at 8-10 weeks placed (midway through the grow-finish period) and 16-18 weeks placed (before first marketing) for PRRSV, *Salmonella enterica,* and *Lawsonia intracellularis*, while for all other pathogens, samples were taken only at the 16-18 weeks placed time point. For pathogens with two sampling times, diagnostic results were combined. For instance, if either the midway or pre-marketing sample was positive, the group was considered positive.

The sampling procedure followed the sample type. For serum samples, 15 blood samples were collected, with one pig sampled from each of 15 pens evenly distributed throughout the barn, immediately before the first marketing for *Mycoplasma hyopneumoniae,* IAV, and PEDV serologic testing (Table 2). For fecal samples, we collected six pools (Table 1) at two intervals: midway through the grow-finish period and before first marketing. Each pool consisted of at least 25g of fecal material collected from the dunging area of six pens selected using systematic spatial sampling. This volume of feces and pooled sample were chosen to optimize the sensitivity of *Salmonella enterica* detection (Arnold and Cook, 2009; Funk et al., 2000). Gloves were changed between each pool to prevent cross-contamination. Oral fluid (OF) samples were collected midway through grow-finish and before first marketing. Unraveled quarter-inch cotton ropes were suspended from the front gate of each pen for at least 20 minutes to ensure single-pen access.

### 2.3. Laboratory Testing

Samples were sent to the Iowa State University Diagnostic Laboratory (ISU-VDL) for testing listed in Tables 1 and 2. Samples positive for PCV2 were genotyped as described in (Franzo and Segalés, 2018) by ORF2 sequencing. PRRSV-positive samples were sequenced for ORF5 (Gauger et al., 2023) in addition to vaccine-specific CLAMP sequencing when a vaccine strain was identified (Gauger et al., 2023). Wild-type positive samples were then classified via PRRSV RFLP patterns, lineages, and variants. A strain was defined as an ORF5 sequence with a unique RFLP, lineage or variant pattern (VanderWaal et al., 2025; Yim-im et al., 2023).

### 2.4 Production Metrics and Vaccine Use

Production data were collected from all 200 wean-to-market pig groups, including i) average daily gain (kg/day) from wean to market, calculated by total gain / total pig days; ii) feed conversion for wean to market, calculated by total feed / total gain; iii) percent mortality from wean to market pigs placed; iv) percent top carcasses, calculated by % full value carcasses sold to the packing plant; v) average carcass weight (kg), which was the sum of hot carcass weights/number of total carcasses. A hot carcass is defined as a carcass immediately after slaughter and before chilling, and hot carcass weight was defined as the weight of the carcass immediately after slaughter and before chilling. Weights were recorded in pounds and converted to kilograms (1 lb = 0.4536 kg); values in lb are given in brackets throughout.

Records on vaccine use along with vaccine brands for all studied pathogens were collected at the sow farms and during the wean-to-market phase. Collected population characteristics of the selected growing pig farms included production type (wean-to-market or nursery-to-market), weaning age (days), number of barns, capacity of sample barns, and number of pigs in sample barns (Table 4).

**Table 4.** Population characteristics, production performance metrics, and vaccination status. Weights are presented in kg and lb.

| **Variable** | **N** | **Distribution: mean (standard deviation), median [interquartile range], and N (%).** |
|---|---|---|
| Weaning age (days) | 200 | 24 [23-24] (min: 19, max: 26) |
| Number of barns per site | 200 | 2 [1-2] (min: 1, max: 10, total: 411) |
| Barn capacity | 195 | 2,400 [1,200-2,400] (min: 100, max: 6,000, total 426,130) |
| Number of pigs in sampled barns | 193 | 2,200 [1,200-2,400] (min: 360, max: 5,400) |
| Average daily gain | 200 | 0.808 kg/day (0.048 kg/day) (min: 0.685 kg/day, max: 0.948 kg/day)<br>1.781 lb/day (0.106 lb/day) (min: 1.510 lb/day, max: 2.090 lb/day) |
| Feed conversion | 200 | 2.60 (0.14) (min: 2.25, max: 3.04) |
| Mortality (%) | 191 | 5.60% [4.33%-7.22%] (min: 1.42%, max: 14.50%) |
| Percentage top carcasses (%) | 190 | 93.02% [91.55%-94.31%] (min: 84.43%, max: 97.88%) |
| Average carcass weight | 199 | 99.95 kg (3.53 kg) (min: 90.38 kg, max: 110.83 kg)<br>220.34 lb (7.77 lb) (min: 199.25 lb, max: 244.34 lb) |
| Production type | 200 |  |
| Nursery-to-finish |  | 78 (39%) |
| Wean-to-finish |  | 122 (61%) |
| PRRSV vaccine | 200 |  |
| Not vaccinated |  | 65 (32.5%) |
| Vaccinated |  | 135 (67.5%) |
| *Lawsonia* vaccine | 100 |  |
| Not vaccinated |  | 22 (22.0%) |
| Vaccinated |  | 78 (78.0%) |
| *Mycoplasma* vaccine | 200 |  |
| Not vaccinated |  | 5 (2.5%) |
| Vaccinated |  | 195 (97.5%) |
| PCV2 vaccine | 100 |  |
| Not vaccinated |  | 0 (0%) |
| Vaccinated |  | 100 (100%) |
| *Salmonella* vaccine | 100 |  |
| Not vaccinated |  | 93 (93.0%) |
| Vaccinated |  | 7 (7.0%) |
| IAV vaccine | 200 |  |
| Not vaccinated |  | 200 (100%) |
| Vaccinated |  | 0 (0%) |

### 2.5. Single and Co- Pathogen Detection

A group was considered positive based on the diagnostic criteria described in Table 3, considering the diagnostic test sensitivity and specificity.

Due to the low number of PEDV positive groups (6/200, 3%), PEDV was not included in further analysis. The presence of *Mycoplasma hyopneumoniae* was examined using ELISA (antibody detection). Twenty-seven of 200 groups (13.5%) tested positive, and all were vaccinated. Of the 27 positive groups, 24 had received a vaccination protocol known to interfere with the ELISA assay (Garcia-Morante et al., 2022). Given the possible influence of vaccination-induced antibody response on ELISA positivity, we examined the effect of the vaccine on ELISA S/P values, which were significant (p<0.05) (Garcia-Morante et al., 2022). Consequently, only three of the 156 groups (2%) vaccinated with one dose of a product known not to interfere with diagnostics were classified as truly *Mycoplasma hyopneumoniae* positive (Garcia-Morante et al., 2022). Thus, *Mycoplasma hyopneumoniae* was excluded from further analysis due to the low number of positive groups. *Lawsonia* was detected by qPCR in 60 of the 100 groups. Of these 100 groups, 42 had a record of using a live vaccine, 30 a killed vaccine, 22 were not vaccinated, and 6 groups were missing vaccine brand information. Because the live oral vaccine is known to cause fecal shedding detectable by PCR (Guedes and Gebhart, 2003), we compared *Lawsonia* detection between vaccine types at each sampling time using Fisher’s exact test. Given the significant association between live vaccine administration and *Lawsonia* detection (<0.05), groups receiving the live vaccine and those with missing vaccination information were excluded from subsequent analyses, leaving 52 total groups for subsequent *Lawsonia* investigation.

Given the widespread use of PRRSV vaccines in wean-to-market commercial production in the U.S., we classified groups as PRRSV-positive if at least one wild-type strain was identified by ORF5 sequencing, regardless of whether wild-type was identified at 8-10 weeks or 16-18 weeks. Groups with PRRSV wild-type (non-vaccine) strain patterns were further grouped into three categories, a) groups with multiple wild-type strains defined as the presence of two or more distinct PRRSV strains, including groups with 1-4-4 L1C.5; b) groups with a single wild-type strain detected, excluding groups with 1-4-4 L1C.5; c) groups positive only for PRRSV 1-4-4 L1C.5 (Supplementary Table S1). This latter category of groups positive for the 1-4-4 L1C.5 variant was analyzed due to the substantial number of groups testing positive exclusively for this variant and its widespread distribution in North America (VanderWaal et al., 2025). Hereafter, we refer to wild type PRRSV as PRRSV. We also used the PCV2 genotype categories to classify groups with PCV2a or PCV2d, these were the only two genotypes observed.

This study also evaluated pathogen co-detection within groups. For each pair of pathogens, we compared groups positive for both pathogens with groups negative for both, regardless of the other pathogens detected; groups positive for only one of the two pathogens were excluded from that comparison. Regression models were fit only to co-occurrence pairs with at least 10 positive groups and 10 negative groups to reduce the influence of sparsity on the coefficient estimation and confidence intervals (Greenland et al., 2016; Peduzzi et al., 1996; Vittinghoff and McCulloch, 2007).

### 2.6. Exploratory Analysis

The summary statistics for the study groups included production type, population size, facility infrastructure, vaccine use, and production performance metrics. Continuous and discrete variables weaning age, number of barns, barn capacity, average daily gain, feed conversion, percent mortality, percent top carcasses, and average carcass weight were tested for normality using the Shapiro-Wilk test (Shapiro and Wilk, 1965). Variables that followed a normal distribution were reported as the average and standard deviation; otherwise, as the median with the interquartile range and the minimum and maximum. Categorical variables, production type (nursery-to-market and wean-to-market) and vaccination use, were summarized as counts and percentages. The distribution of production performance data was also analyzed using the MAD (median absolute deviation) method (Z-score > 4) (Leys et al., 2013; Rousseeuw and Croux, 1993) to identify outliers, which were removed before further analysis. We also compared each production outcome between positive and negative groups for PRRSV, *Salmonella*, PCV2 and IAV to describe differences between positive and negative groups, not adjusted for production type, vaccination, or clustering. In addition, we compared each production outcome between groups with a *Lawsonia* level of log_10_ 7 genomic copies/g and higher (Ct ≤20) due to previous literature suggesting a greater disease impact at this detection level (Burrough et al., 2015; Collins and Barchia, 2014) and groups with a negative result (Ct >35) (Supplementary Table S2).

### 2.7. Statistical Analysis

Multivariable mixed linear models were used to evaluate the associations between the presence of single and multiple pathogens and production performance outcomes. Pathogen-specific vaccination use was included *a priori* as a potential confounder (Dohoo et al., 2014) because vaccination can reduce pathogen detection (e.g., PRRSV (Linhares et al., 2012), *Lawsonia* (Jacobs et al., 2020), and *Salmonella* (Leite et al., 2025) shedding) and improve production performance (Cano et al., 2016; Jacobs et al., 2020). Because all groups were vaccinated for PCV2 and none were vaccinated for IAV, we did not examine the effect of vaccine use for these pathogens. We included the production type variable *a priori* in all models as a structural confounder because pigs placed after being in a nursery (nursery-to-market) versus at weaning (wean-to-market) can differ in pathogen exposure (Fangman et al., 2001). The unit of analysis was the group of pigs placed, clustered by location (farm location referred to as site hereafter) and sow farm source. The 200 groups were placed on 153 farms: 118 farms (77.1%) received a single group during the study period, and 35 sites (22.9%) were used repeatedly, receiving two or more groups that together accounted for 41.0% of the groups (82/200). The placed pigs were sourced from 38 sow farms: 9 sow farms (23.7%) supplied pigs to single groups, and 29 (76.3%) supplied two or more groups. Ignoring such hierarchical structure of the data would underestimate the standard errors between clusters (Dohoo et al., 2014), for sow and site were considered during model selection. We calculated clustering by intraclass correlation (ICC) and the design effect (Dohoo et al., 2014) for sow and site. The ICC ranged from 0.07 to 0.45 for sow farm and from 0.18 to 0.66 for site, but the design effect was larger for sow farm (1.6 to 4.5) than for site (1.1 to 1.4). Therefore, we first tested a random intercept for sow farm against the model without random intercepts. We then tested a random intercept for site, in addition to sow farm when the sow farm intercept was retained, or alone when it was not. A random intercept was retained when a likelihood-ratio test between models fitted by maximum likelihood gave p<0.05.

#### 2.7.1. Single Pathogen Models

For each pathogen and production performance outcome, a separate linear mixed model was fitted as follows:

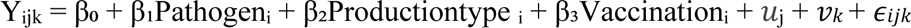

Where, Yᵢ_jk_ the production performance outcome for group *i* from sow farm *j* in site *k*, β₁ is the adjusted mean difference between pathogen-positive and pathogen-negative groups, β₂ is for production type, β₃ for pathogen-specific vaccination used when applicable, *u_j_* and *v_k_* are the random intercepts for sow farm and/or site, respectively, each included only when retained by the selection described earlier; otherwise, a linear model was used; and *ε_ijk_*is the residual error. Regression coefficients, 95% confidence intervals (95% CI), and p-values were extracted from each model, with mixed models fitted by restricted maximum likelihood. We also calculated the relative percent changes by dividing each coefficient and its 95% confidence interval by the corresponding reference-group mean and multiplying by 100.

#### 2.7.2. Multiple Pathogen Models

We evaluated multiple pathogen detections among 10 pathogen combinations: IAV, PCV2, *Salmonella*, *Lawsonia*, PRRSV, three PRRSV strain categories, and two PCV2 genotype categories, thus retaining 36 for analysis, those with at least 10 farms in the positive and negative groups (Supplementary Table S3). For each pairwise co-infection and production outcome, we fitted a separate linear mixed model as follows:

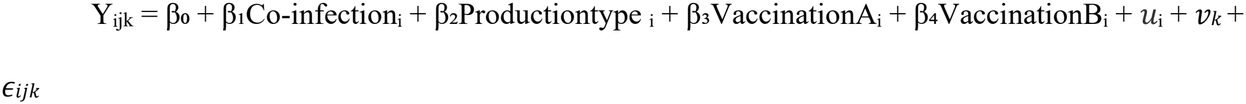

Where, Yᵢ_jk_ the production performance outcome for group *i* from sow farm *j* in site *k*, β₁ is the difference in Yᵢ between co-infection-positive and co-infection-negative groups, β₂ is production type, and β₃ and β₄ adjust for pathogen-specific vaccination use for the two pathogens included in the pairwise combination, when applicable, *u_j_*and *v_k_* are the random intercepts for sow farm and/or site, each included only when retained by the selection described earlier, otherwise, a linear model was used, and *ε_ijk_*is the residual error. Regression coefficients, 95% CIs, and p-values were extracted from each model, with mixed models fitted by restricted maximum likelihood. We calculated the relative percent changes by dividing each coefficient and its 95% confidence interval by the corresponding reference-group mean and multiplying by 100. For pathogens for which only the first 100 groups were tested, pairwise status was limited to the first 100 groups (e.g., presence of PRRSV and *Salmonella* was restricted to the first 100 groups, as *Salmonella* pooled fecal samples were tested only for the first 100 groups).

### 2.8. Economic Analysis

To estimate the economic impact of pathogen infection, return on variable cost (ROVC) (Alves et al., 2022) was calculated for each pathogen and co-infection group that demonstrated statistically significant differences in the production parameters evaluated on a per head marketed basis. Groups classified as pathogen-positive were compared against pathogen-negative herds. ROVC was selected as a metric of economic performance because it provided a standardized approximation of short-term profitability while excluding fixed or indirect costs that vary widely and are idiosyncratic across production systems (e.g., facility depreciation, labor structure, and financing) (McBride and Key, 2003). The ROVC model used in this analysis is presented below. To account for uncertainty and variability in biological performance and market conditions, the model incorporated stochastic inputs and used a double-loop Monte Carlo simulation to evaluate economic outcomes across a broad range of plausible scenarios (Pfuderer et al., 2022).

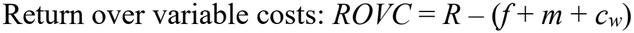

Where: *R* = realized revenue from price adjusted by packer metrics and culls, *f* is feed cost, *m* the mortality losses due to sunk feed and weaned pig procurement costs and *ROVC* opportunity cost, *c_w_* is weaned pig procurement cost.

For each statistically significant production parameter, a triangular probability distribution was fitted to the observed data (Hudak, 1994). The minimum and maximum values of each distribution were defined by the minimum and maximum observed values in the dataset, respectively (Hudak, 1994). Because the true population means for each production parameter were fixed but unknown and subject to sampling uncertainty, the mode was evaluated as the second-order component of the double-loop simulation using scenarios in which the true mean corresponded to values within the 95% confidence interval (Spiegelhalter and Best, 2003; Zhu et al., 2020).

Random selection of the mean was used to assess the robustness of estimated disease-associated costs across the full range of empirically supported parameter values (Campbell et al., 2015; Nuijten, 2005). The objective of this analysis was not to assign probability to specific values within the confidence interval, but rather to determine whether conclusions regarding the economic impact of disease were sensitive to uncertainty in mean production parameter estimates. We interpreted consistency of economic outcomes across these scenarios as evidence that estimated disease costs were robust to plausible variation in the underlying mean production estimates (Campbell et al., 2015; Spiegelhalter and Best, 2003).

We also developed stochastic price distributions using historical market data. Specifically, we fit these distributions to the preceding 10 years of the US Department of Agriculture’s (USDA) reported prices for market hogs (https://mymarketnews.ams.usda.gov/), weaned pigs, and major feed ingredients (https://mymarketnews.ams.usda.gov/) (Supplementary Table S4). They were truncated to historic highs and lows. Market hog values were further adjusted using a proprietary packer valuation matrix (Tokach and Henry, 2008) used by many of the farms that participated in this study. The percentage of top carcasses (full value) was used to estimate realized revenue across marketing categories (Pfuderer et al., 2022).

Feed costs were estimated by combining stochastic feed ingredient prices fit to the preceding 10 years of USDA prices with a standardized wean-to-finish phased feed ration, thereby estimating feed cost per ton and total feed cost per pig under simulated market conditions (*Nutrient Requirements of Swine*, 2012; Pfuderer et al., 2022; USDA, 2026).

Production variables that did not differ significantly (p > 0.05) between pathogen-positive and pathogen-negative groups were held constant across simulations to isolate the economic impact attributable solely to statistically significant differences. This increases confidence in attributing an economic value to parameters that were unequivocally altered in association with each pathogen and pathogen co-detection. *Salmonella*, *Lawsonia*, and PCV2 were not significantly associated with any production outcome in the mixed models when evaluated as single pathogens. However, in an exploratory analysis (Supplementary Table S6), we estimated their respective cost per pig using the statistically significant outcomes comparing their positive and negative groups.

To evaluate the cost of co-infections, when parameters of a co-infection were not observed in a single infection, we added the significantly altered parameters found in co-infection to those of the single infection to estimate the cost of the co-infection. This was done to ensure that the smaller co-infection sample size did not limit a precise estimate of the true cost of pathogens in a pairwise co-infection where one pathogen already had characterized altered parameters. If the co-infection led to the same parameters (i.e., ADG, Mortality) as a single infection, those were used to estimate co-infection cost.

### 2.9 National Annual Cost of Disease

Annual cost of disease was calculated using the USDA December 2025 Daily Livestock and Poultry Slaughter report for total hogs slaughtered (U.S. Department of Agriculture, Agricultural Marketing Service, 2025). Total hogs slaughtered in 2025 (127,605,327) served as an approximation of the annual total inventory of market hogs subject to disease cost. We averaged our pathogen occurrence (IAV 84.5% and PRRSV 50.0%) with the median occurrence from the literature and our combined data (IAV 87.55% and PRRSV 58.35%; Supplementary Section 1), resulting in an IAV average of 86.03% (range: 85.27%-86.79%) and a PRRSV average of 54.18% (range: 45.59%-62.02%). Annual total inventory was multiplied by the average occurrence rate and the average, maximum, and minimum disease cost to estimate the annual total cost of disease. In the case of PRRSV, the maximum national disease cost reflects the average of the maximum costs across the single pathogen PRRSV categories to account for the chances that PRRSV can have greater maximum costs depending on the number and type of wild-type strains that are prevalent in any given year. For pairwise pathogens, we used only the occurrence rates from this study because no supporting sources were found evaluating co-infection prevalence.

### 2.10 Software

All data management, statistical modeling, and visualization were performed in R (v4.5.2) (R Core Team, 2025). Core analytical packages included dplyr (Wickham et al., 2014) for data manipulation, ggplot2 for visualization, gtsummary (Sjoberg et al., 2021; Wickham, 2016), and broom (Robinson et al., 2014) for coefficient extraction. Linear mixed models were fitted with the lme4 (Bates et al., 2015) and lmerTest (Kuznetsova et al., 2017) packages. Regression diagnostics and reporting were performed using sjPlot (Lüdecke, 2013) for model summaries and jtools (Long, 2024) for coefficient plotting. Geospatial mapping and spatial data processing were conducted using the sf (Pebesma, 2018) ggspatial (Dunnington, 2017), and tigris (Walker, 2016) packages, utilizing U.S. Census Bureau TIGER/Line shapefiles. Statistical significance was set at α = 0.05 for all tests.

## 3. Results

### 3.1 Population characteristics and production metrics

The study included 200 wean to market pig groups across seven U.S. states (Figure 1). Production performance data for 200 groups were available for average daily gain, feed conversion, mortality, and percent of top carcasses, while average carcass weight was available for 199 groups. No outliers were identified for average daily gain, feed conversion, or average carcass weight; nine mortality observations and ten percent top carcass observations were excluded only from analyses of those respective production outcomes.

Of the 200 groups, 78 were nursery-to-finish, and 122 were wean-to-finish (Table 4). The median age of placed pigs was 24 days; sites had a median of two barns, with a median barn capacity of 2,400 and 2,200 pigs placed (Table 4). The studied groups showed an average daily gain of 0.808 kg/day [1.78 lb/day], feed conversion of 2.60, and an average carcass weight of 99.95 kg [220.34 lb] (Table 4 and Supplementary Figure S1). The median mortality percentage was 5.60%, and 93.02% of carcasses were top carcasses (Table 4). Most groups were vaccinated against viral pathogens other than IAV, while only 7 (7%) were vaccinated against *Salmonella* (Table 4).

### 3.2. Single and Multiple Pathogen Occurrence

The distribution of positive groups for a single pathogen was as follows: 100 (50.0%) for PRRSV, of which 45 (22.5%) were PRRSV 1-4-4 L1C.5, 41 (20.5%) had single wild-type strain and 14 (7.0%) had multiple wild-type strains (Table 5 and Supplementary Table S5 for the full distribution of all detected strains), 25 groups (48.1%) were positive for *Lawsonia*, 68 (68.0%) for *Salmonella*, 169 (84.5%) were positive for IAV, and 73 (73.0%) for PCV2, of which 36 (36.0%) were genotyped as PCV2d, 14 (14.0%) were PCV2a (Table 5). Among the first 100 enrolled groups tested for all pathogens, most groups had two or more pathogens (Figure 2). The most common pairwise pathogens were IAV and PCV2, with 62 (62.0%) groups being positive. Supplementary Table S3 describes the proportion of pathogen co-occurrence. Among the PRRSV strains, PRRSV 1-4-4 L1C.5 was most often co-detected in groups with IAV (22.0%), while PCV2d (30.0%) was more frequently co-detected with IAV than PCV2a (12.0%) (Supplementary Table S3).

**Figure 2.**
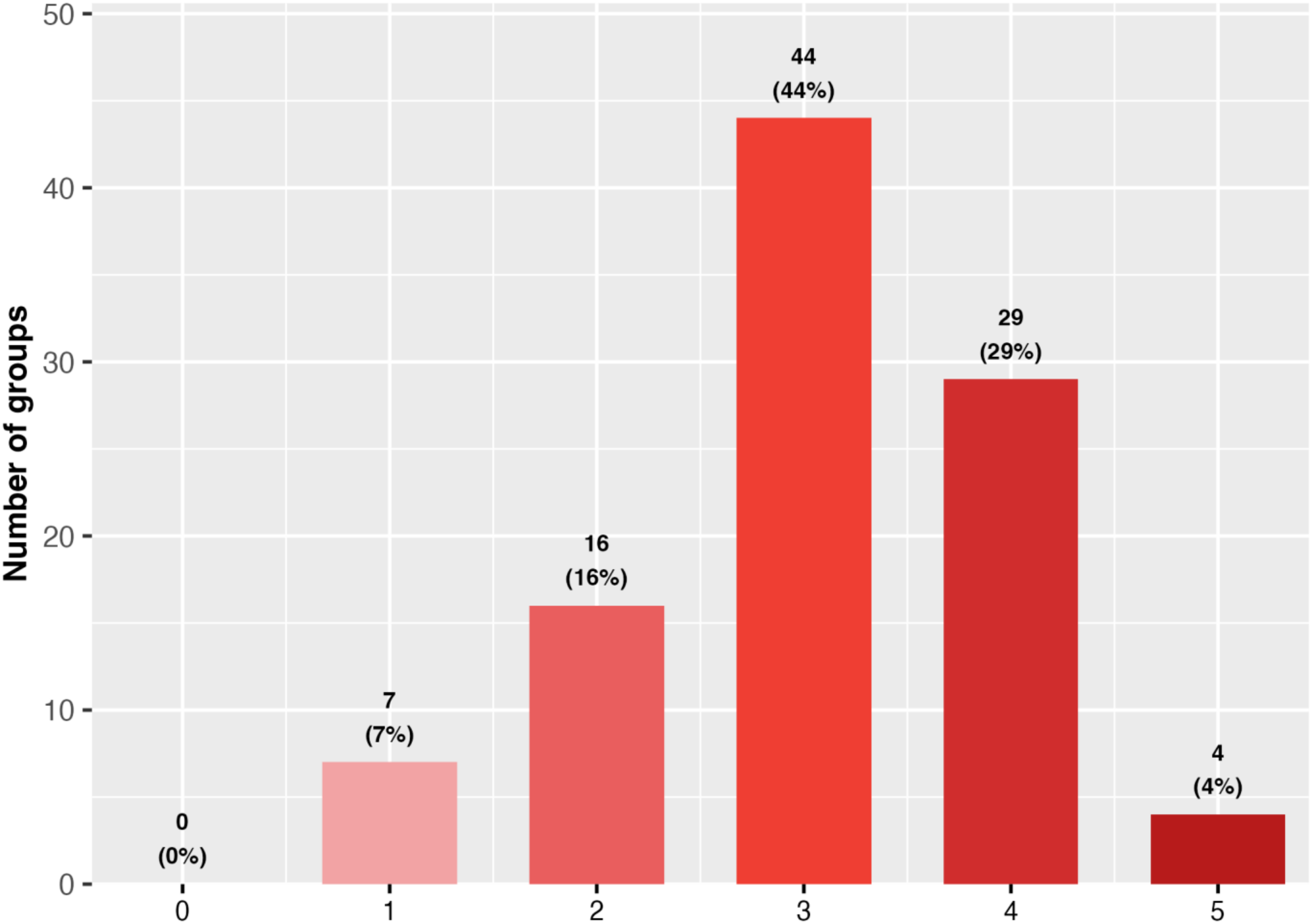
Distribution of the number of pathogens detected per pig group placed from high-health sow farms among the first 100 groups tested for PRRSV, IAV, *Lawsonia*, *Salmonella*, and PCV2.

**Table 5.** The distribution of single-pathogen detection in groups of wean to market pigs tested for each pathogen.

| **Pathogen** | **Positive N (%)** | **Negative N (%)** |
|---|---|---|
| IAV | 169 (84.5%) | 31 (15.5%) |
| PRRSV | 100 (50.0%) | 100 (50.0%) |
| Single PRRSV wild-type strain* | 41 (20.5%) | 159 (79.5%) |
| PRRSV 1-4-4 L1C.5 | 45 (22.5%) | 155 (77.5%) |
| Multiple PRRSV wild-type strains* | 14 (7.0%) | 186 (93.0%) |
| PCV2 | 73 (73.0%) | 27 (27.0%) |
| PCV2a** | 14 (14.0%) | 86 (86.0%) |
| PCV2d** | 36 (36.0%) | 64 (64.0%) |
| *Salmonella* | 68 (68.0%) | 32 (32.0%) |
| *Lawsonia\*\*\** | 25 (48.1%) | 27 (51.9%) |

\* Supplementary Table S1 lists the strains within single and multiple PRRSV wild-type strain(s).
\*\* Genotyping was performed in only 50 of the 73 PCV2-positive groups due these groups having a sufficient quantity of PCV2 in sample.

### 3.3. Single Pathogen Models

#### 3.3.1. PRRSV

PRRSV-positive groups had increased mortality by 1.13 percentage points (95% CI: 0.41, 1.86) and lower percentages of top carcasses by -1.07 percentage points (95% CI: -1.81, -0.33), average daily gain by -0.025 kg/day (95% CI: -0.036, -0.015) [-0.055 lb/day (95% CI: -0.079, -0.032)], and average carcass weight by -1.22 kg (95% CI: -2.14, -0.30) [-2.69 lb (95% CI: -4.71, -0.66)] compared with PRRSV negative groups (Table 6). No significant association was observed for feed conversion. The unadjusted comparison between positive and negative groups found the same significant differences as the mixed model described earlier (Supplementary Table S2). When PRRSV-positive groups were categorized by strain pattern, groups with multiple wild-type strains had higher mortality and lower percentages of top carcasses, average daily gain, and average carcass weight than PRRSV-negative groups (Table 6). Groups with a single wild-type strain were associated only with lower average daily gain (Table 6). In contrast, groups with the PRRSV 1-4-4 L1C.5 strain had higher mortality and lower percentages of top carcasses, average daily gain, and average carcass weight (Table 6).

**Table 6.** Regression estimates (β) and relative differences of statistically significant (p<0.05) single and pairwise pathogen effects on production performance metrics.

| **Single pathogen** |  |  |  |  |  | **Pairwise pathogens** |  |  |  |  |  |
| Pathogen | N<sup>a</sup> | Random intercepts<sup>b</sup> | β (95% CI) | Relative change, % (95% CI) | P-value | Pathogen combination | N<sup>a</sup> | Random intercepts<sup>b</sup> | β (95% CI) | Relative change, % (95% CI) | P-value |
|---|---|---|---|---|---|---|---|---|---|---|---|
| **Average daily gain (kg/day)** |  |  |  |  |  |  |  |  |  |  |  |
| IAV | 200 | Sow farm and site | −0.031 (−0.045, −0.017) | −3.67 (−5.39, −1.96) | < 0.001 | IAV & PRRSV | 123 | Sow farm and site | −0.051 (−0.067, −0.034) | −6.01 (−7.99, −4.02) | < 0.001 |
| Multiple PRRSV wild-type strains | 200 | Sow farm and site | −0.040 (−0.061, −0.019) | −4.89 (−7.43, −2.35) | < 0.001 | IAV & PRRSV 1-4-4 L1C.5 | 71 | Sow farm and site | −0.055 (−0.078, −0.032) | −6.49 (−9.22, −3.77) | < 0.001 |
| PRRSV | 200 | Sow farm and site | −0.025 (−0.036, −0.015) | −3.06 (−4.34, −1.78) | < 0.001 | - | - | - | - | - | - |
| PRRSV 1-4-4 L1C.5 | 200 | Sow farm and site | −0.027 (−0.041, −0.013) | −3.28 (−4.94, −1.61) | < 0.001 | - | - | - | - | - | - |
| Single PRRSV wild-type strain | 200 | Sow farm and site | −0.019 (−0.032, −0.006) | −2.32 (−3.92, −0.73) | 0.005 | - | - | - | - | - | - |
| **Feed conversion** |  |  |  |  |  |  |  |  |  |  |  |
| - | - | - | - | - | - | PRRSV & *Salmonella* | 43 | Sow farm | 0.100 (0.018, 0.181) | 3.91 (0.72, 7.10) | 0.018 |
| - | - | - | - | - | - | PRRSV 1-4-4 L1C.5 & *Salmonella* | 26 | None | 0.140 (0.024, 0.256) | 5.49 (0.93, 10.05) | 0.020 |
| **Mortality (%)** |  |  |  |  |  |  |  |  |  |  |  |
| IAV | 191 | Sow farm | 1.03 (0.04, 2.01) | 20.29 (0.89, 39.69) | 0.041 | IAV & PRRSV | 116 | None | 1.50 (0.36, 2.65) | 29.79 (7.08, 52.50) | 0.011 |
| Multiple PRRSV wild-type strains | 191 | Sow farm | 2.01 (0.49, 3.53) | 36.57 (8.88, 64.25) | 0.010 | IAV & PRRSV 1-4-4 L1C.5 | 69 | None | 1.74 (0.34, 3.14) | 34.43 (6.75, 62.12) | 0.016 |
| PRRSV | 191 | Sow farm | 1.13 (0.41, 1.86) | 20.63 (7.40, 33.86) | 0.002 | PCV2 & PRRSV | 47 | Sow farm | 1.96 (0.01, 3.90) | 35.51 (0.22, 70.80) | 0.049 |
| PRRSV 1-4-4 L1C.5 | 191 | Sow farm | 1.26 (0.33, 2.18) | 22.93 (6.08, 39.78) | 0.008 | - | - | - | - | - | - |
| **Top carcasses (%)** |  |  |  |  |  |  |  |  |  |  |  |
| **Single pathogen** |  |  |  |  |  | **Pairwise pathogens** |  |  |  |  |  |
| Pathogen | N<sup>a</sup> | Random intercepts<sup>b</sup> | β (95% CI) | Relative change, % (95% CI) | P-value | Pathogen combination | N<sup>a</sup> | Random intercepts<sup>b</sup> | β (95% CI) | Relative change, % (95% CI) | P-value |
| Multiple PRRSV wild-type strains | 190 | None | −2.04 (−3.60, −0.48) | −2.19 (−3.86, −0.52) | 0.011 | IAV & PRRSV | 115 | None | −1.31 (−2.50, −0.12) | −1.40 (−2.68, −0.13) | 0.031 |
| PRRSV | 190 | None | −1.07 (−1.81, −0.33) | −1.15 (−1.94, −0.36) | 0.005 | IAV & PRRSV 1-4-4 L1C.5 | 68 | None | −1.89 (−3.33, −0.46) | −2.02 (−3.56, −0.49) | 0.011 |
| PRRSV 1-4-4 L1C.5 | 190 | None | −1.23 (−2.16, −0.30) | −1.32 (−2.32, −0.32) | 0.010 | - | - | - | - | - | - |
| **Average carcass weight (kg)** |  |  |  |  |  |  |  |  |  |  |  |
| IAV | 199 | Sow farm | −2.12 (−3.37, −0.88) | −2.09 (−3.32, −0.86) | < 0.001 | IAV & PRRSV | 122 | Sow farm and site | −2.52 (−3.78, −1.27) | −2.49 (−3.73, −1.25) | < 0.001 |
| Multiple PRRSV wild-type strains | 199 | Sow farm and site | −2.14 (−3.96, −0.32) | −2.13 (−3.94, −0.32) | 0.022 | IAV & PRRSV 1-4-4 L1C.5 | 70 | Sow farm and site | −2.65 (−4.30, −0.99) | −2.62 (−4.25, −0.98) | 0.002 |
| PRRSV | 199 | Sow farm and site | −1.22 (−2.14, −0.30) | −1.21 (−2.13, −0.30) | 0.010 | - | - | - | - | - | - |
| PRRSV 1-4-4 L1C.5 | 199 | Sow farm and site | −1.65 (−2.83, −0.46) | −1.64 (−2.81, −0.46) | 0.007 | - | - | - | - | - | - |

<sup>a</sup> Number of groups.
<sup>b</sup> Random intercepts kept in the model. Sow farm: sow farm of origin of the group. Site: farm location. None: no random intercept linear model was used.

#### 3.3.2. Salmonella

*Salmonella*-positive groups were not significantly (p<0.05) associated with any of the five production metrics evaluated in the mixed models (Supplementary Table S6). The unadjusted comparison found that feed conversion was significantly different between the positive and negative groups (p=0.050) (Supplementary Table S2).

#### 3.3.3. PCV2

PCV2-positive groups were not significantly (p<0.05) associated with any of the five production metrics evaluated in the mixed model (Supplementary Table S6). However, in the exploratory evaluation, when we compared the distribution of positive and negative groups via a Wilcoxon rank-sum test, PCV2-positive groups had a lower median carcass weight than PCV2-negative groups (p=0.032), while the other outcomes did not differ (Supplementary Table S2).

#### 3.3.4. IAV

Groups positive for IAV showed increased mortality by 1.03 percentage points (95% CI: 0.04, 2.01), lower average daily gain by -0.031 kg/day (95% CI: -0.045, -0.017) [-0.068 lb/day (95% CI: -0.100, -0.036)], and lower average carcass weight by -2.12 kg (95% CI: -3.37, -0.88) [-4.68 lb (95% CI: -7.43, -1.93)] compared with IAV-negative groups (Table 6). No significant associations were observed for feed conversion or percentage of top carcasses. The unadjusted exploratory comparison between positive and negative groups found differences in the same production performance metrics as those of the mixed model (Supplementary Table S2).

#### 3.3.5. Lawsonia

*Lawsonia* positive groups were not significantly associated with any of the production performance outcomes in the mixed models. Because previous studies have associated shedding of 7.0 log_10_ genomic copies/g or higher (Ct ≤20) with greater lesions and performance loss (Burrough et al., 2015; Collins and Barchia, 2014), we also compared groups with at least one fecal sample at Ct ≤20 (n = 5) with PCR-negative groups (n = 27). Groups with a Ct ≤20 had higher median mortality (p=0.019) and a lower median percentage of top carcasses (p=0.030), whereas average daily gain, feed conversion, and carcass weight did not significantly differ (Supplementary Table S2).

### 3.4. Pairwise Pathogen Models

Groups positive for both PCV2 and PRRSV had higher mortality than groups negative for both pathogens, by 1.96 percentage points (95% CI: 0.01, 3.90). Groups positive for both IAV and PRRSV had higher mortality, by 1.50 percentage points (95% CI: 0.36, 2.65), and a lower percentage of top carcasses (-1.31 percentage points; 95% CI: -2.50, -0.12), average daily gain (-0.051 kg/day; 95% CI: -0.067, -0.034) [-0.112 lb/day (95% CI: -0.149, -0.075)] and average carcass weight (-2.52 kg; 95% CI: -3.78, -1.27) [-5.56 lb (95% CI: -8.32, -2.80)] than groups negative for both pathogens. Groups positive for IAV and PRRSV 1-4-4 L1C.5 showed the same pattern, with higher mortality and lower percentages of top carcasses, average daily gain, and carcass weight. PRRSV and *Salmonella* and PRRSV 1-4-4 L1C.5 and *Salmonella* were associated with poorer feed conversion (Table 6). The list of non-significant single and pairwise pathogens is shown in Supplementary Table S6.

### 3.5. Cost of Disease

Table 7 summarizes economic outcomes, including the average, median, minimum, and maximum expected cost per head associated with pathogen infection. Minimum and maximum costs illustrate best- and worst-case scenarios, given possible disease impacts and market conditions. This allows for a more thorough risk assessment of potential disease costs and efficient allocation of resources toward mitigation and management by producers (Breuer, 2006). Average costs are shown in addition to median to establish the costs faced by producers given variable pathogen impacts and market conditions. These findings highlight the economic uncertainty and risk introduced by pathogen presence when biological performance variability and market dynamics are considered concurrently.

**Table 7.** Cost per pig associated with single and multiple pathogens from significantly impacted production metrics.

| **Pathogens detected** | **Average cost** | **Median cost** | **Minimum cost** | **Maximum cost** |
|---|---|---|---|---|
| **Single pathogen** |  |  |  |  |
| IAV | \$5.06 | \$4.82 | \$1.91 | \$11.83 |
| PRRSV | \$4.56 | \$4.49 | \$2.32 | \$7.56 |
| Single PRRSV wild-type strain | \$2.27 | \$2.15 | \$0.69 | \$5.80 |
| PRRSV 1-4-4 L1C.5 strain | \$5.03 | \$5.06 | \$1.31 | \$9.31 |
| Multiple PRRSV wild-type strains | \$9.80 | \$9.73 | \$3.66 | \$18.50 |
| **Pairwise pathogens** |  |  |  |  |
| IAV & PRRSV | \$11.33 | \$11.15 | \$6.55 | \$19.02 |
| PCV2 & PRRSV | \$7.14 | \$6.54 | \$1.77 | \$20.53 |
| PRRSV & *Salmonella* | \$6.82 | \$6.78 | \$2.96 | \$11.49 |
| IAV & PRRSV 1-4-4 L1C.5 | \$11.37 | \$11.18 | \$7.21 | \$17.57 |
| PRRSV 1-4-4 L1C.5 & *Salmonella* | \$7.27 | \$7.32 | \$1.78 | \$13.53 |

### 3.6. Annual National Cost of Disease

Using the average disease occurrence in this study combined with the literature data (Supplementary Section 1), we estimated that the highest annual national cost was for groups with IAV & PRRSV, in which the average annual cost was $694.1 million, with estimates ranging from $401.1 million to $1.17 billion (Table 8). This was followed by IAV at $555.1 million (range: $208.3 million to $1.31 billion), PCV2 & PRRSV at $355.6 million (range: $88.2 million to $1.02 billion), PRRSV at $315.1 million (range: $135.2 million to $814.3 million), and PRRSV & *Salmonella* at $287.3 million (range: $124.6 million to $483.9 million) (Table 8).

**Table 8.** National annual estimated cost of single and multiple pathogens to growing pigs.

| Pathogen | Average cost | Median cost | Minimum cost | Maximum cost |
|---|---|---|---|---|
| **Single pathogen** |  |  |  |  |
| IAV | \$555,143,257 | \$528,929,361 | \$208,274,477 | \$1,309,606,024 |
| PRRSV | \$315,093,527 | \$310,619,057 | \$135,208,986 | \$814,336,382 |
| **Pairwise pathogen** |  |  |  |  |
| IAV & PRRSV | \$694,111,025 | \$683,231,909 | \$401,099,676 | \$1,165,168,478 |
| PCV2 & PRRSV | \$355,566,797 | \$325,542,266 | \$88,219,106 | \$1,021,470,564 |
| PRRSV & *Salmonella* | \$287,271,805 | \$285,605,677 | \$124,584,310 | \$483,919,755 |

## 4. Discussion

This study investigated the effects of endemic respiratory, systemic, and enteric pathogens on production performance metrics across 200 wean-to-market pig groups placed from high-health sow farms and estimated per-head and annual costs to the growing pig population of the U.S. swine industry. We demonstrated how single- and multiple-pathogen occurrence affects production performance by investigating average carcass weight, average daily gain, feed conversion, mortality, and top carcasses. The negative impacts and costs of single pathogens were significant for IAV and PRRSV and at the PRRSV strain levels. Our findings revealed that the occurrence of multiple pathogens further increases the negative impact observed with single pathogens, suggesting a cumulative burden of concurrent pathogen presence, with one of the most common pairs being IAV and PRRSV, which had an occurrence rate of 48% of the groups and reduced average carcass weight significantly by -2.52 kg [-5.56 lb] (relative decrease of -2.49%), average daily gain by -0.051 kg/day [-0.112 lb/day] (relative decrease of -6.01%), percentage of top carcasses by -1.31 percentage points (relative decrease of - 1.40%), and increased in mortality by 1.50 percentage points (relative increase of 29.79%). The per-head economic analysis estimated losses for groups with IAV and PRRSV co-detection at an average of $11.33 per pig (range: $6.55-$19.02/pig). By comparison, single-pathogen estimates averaged $4.56 per pig for PRRSV (range: $2.32-$7.56/pig) and $5.06 per pig for IAV (range: $1.91-$11.83/pig). PRRSV and IAV co-detections had a more-than-additive effect, costing an additional $1.71 per pig, or a 17.8% increase beyond the sum of single-pathogen costs. Ultimately, our results demonstrated the critical role of multiple pathogen circulation in the costs of wean-to-market operations and, to the authors’ knowledge, this is the first to examine the co-occurrence of IAV, PEDV, *Mycoplasma hyopneumoniae*, PCV2, *Salmonella*, *Lawsonia*, and PRRSV together with economic impact metrics. A notable additional contribution of this work extends beyond per-head cost calculation by providing estimated annual national costs for single pathogens, including PRRSV at an estimated maximum of $814 million and IAV at $1.31 billion.

PCV2-positive groups had a median carcass weight 2.09 kg [4.60 lb] lower than PCV2-negative groups (99.06 kg [218.40 lb] vs 101.15 kg [223.00 lb], p = 0.032), but PCV2 detection was not associated with carcass weight in the mixed model (p=0.179). One justification for this finding could be that PCV2 status was not part of the criteria used to classify the sow farms from which our wean-to-market pigs were sourced, and groups from the same sow farm tended to have the same PCV2 status (ICC 0.62). For instance, 54 of the 73 PCV2-positive groups came from sow farms that supplied only PCV2-positive groups. Thus, the lower carcass weight of PCV2-positive groups may partly reflect differences between sow farms rather than PCV2 alone. Nonetheless, PCV2-positive groups still had lower carcass weight in the mixed model (-1.11 kg; 95% CI: -2.73, 0.52) [-2.44 lb (95% CI: -6.02, 1.14)], so we cannot rule out an effect of PCV2 on carcass weight. With only 27 PCV2-negative groups and 8 sow farms supplying both PCV2-positive and PCV2-negative groups, our study had limited power to separate the effect of PCV2 from that of the sow farm. We argue that larger studies are needed to better characterize the effect of PCV2 on carcass weight and other production parameters. Still, when we compared the distribution of positive and negative groups, PCV2-positive groups had an average cost of $1.14/pig (range: $0.24-$3.04/pig), without adjusting for fixed effects. An effect on market weight has been previously attributed to PCV2 subclinical infections, even in vaccinated populations (Alarcon et al., 2013). Because all groups in our study were vaccinated for PCV2, we believe this contributed to attenuating the pathogen’s effect and to the non-significant impact on the other production metrics. Regardless, groups with PCV2 and PRRSV had 1.96 percentage points higher mortality (relative increase of 35.51%). This co-infection has been described before under experimental conditions as resulting in increased disease severity and mortality (Harms et al., 2001; Rovira et al., 2002). We detected only PCV2a and PCV2d genotypes in the population studied (Table 5), this observed positivity rate is within global estimates of PCV2 genotype prevalence (Franzo et al., 2024). Recently, studies have shown that vaccines with homologous protection to PCV2, particularly those that include the PCV2d genotype, can provide greater protection, including under co-infection with PRRSV (Desrosiers et al., 2026; Kroeger et al., 2025). Vaccinating the sow herd can also affect PCV2 transmission and consequent production performance (Pleguezuelos et al., 2021). Thus, further studies on sow herd status of PCV2 infection and vaccination, along with vaccination of pigs with a vaccine combining PCV2a and PCV2d antigens (Kaiser et al., 2026), could present opportunities to investigate and potentially mitigate the effects of PCV2, as the pig population included in this study did not receive vaccines containing a PCV2d antigen.

As reported in the literature (Dion et al., 2026; Holtkamp et al., 2013; Nathues et al., 2017; Zhang et al., 2022), we also observed increased mortality associated with PRRSV. In our cohort, mortality increased by 1.13 percentage points, with a median mortality of 5.60%. This represented a 20.63% increase in mortality when comparing PRRSV positive and negative groups. It is worth noting that others have reported much higher mortality rates in PRRSV positive pigs reaching an increase of 198.25% (5.14% to 15.33%) (Moura et al., 2021). Notably, despite the detection of known virulent PRRSV strains such as 1-4-4 L1C.5, PRRSV-related mortality increased only slightly in our study. This could be due to the high health status of pigs at weaning, with the corresponding lack of systemic bacterial pathogens. This observation merits further investigation and likely makes the estimates of disease parameters in this study conservative. We also showed that the presence of multiple wild-type strains had the greatest impact on mortality, increasing it by 2.01 percentage points, which, relative to PRRSV negative groups, represents a 36.57% increase. In comparison, groups with only the PRRSV 1-4-4 L1C.5 strain had a 1.26 percentage point increase in mortality, equivalent to a 22.93% relative increase compared with groups without PRRSV. Indeed, multiple strains may reflect more complex infection dynamics and greater challenge pressure. Greater genetic diversity among circulating PRRSV strains has been associated with increased mortality in Italian nursery farms with PRRSV-1 (Romeo et al., 2023). In addition, we found that PRRSV reduced the percentage of top carcasses. While direct evidence on its impact on top carcass losses is limited, PRRSV-positive pigs have been shown to produce leaner carcasses with lower yield percentages (Schweer et al., 2017). We also demonstrated the impact of PRRSV on average daily gain and average carcass weight, which was expected, since infection can reduce feed intake, feed efficiency, and nutrient utilization (Helm et al., 2020; Schweer et al., 2017). Studies in growing pigs have also shown that PRRSV detection and earlier PRRSV introduction are associated with poorer wean-to-market productivity and reduced growth performance (Dion et al., 2026; Moura et al., 2021). Our findings on the stronger impact observed in groups with multiple wild-type strains may reflect prolonged or multiple pathogen introductions. Although the co-circulation of multiple wild-type strains has been documented in commercial growing pig herds, to our knowledge, our study is the first to directly link this detection pattern to greater severity and reduced growing pig production performance under field conditions.

IAV affected all production metrics except feed conversion and percentage of top carcasses (Table 6). IAV can reduce growth and has been less linked to increased mortality (Er et al., 2014; Salvesen and Whitelaw, 2021). In a high-health population such as the one we studied, it still increased mortality by 1.03 percentage points compared with IAV-negative groups. The economic impact of IAV as a single pathogen was comparable to that of PRRSV, averaging $5.06/pig (range: $1.91-$11.83/pig) compared with $4.56/pig for PRRSV (range: $2.32-$7.56/pig). One of the most relevant observations we made was on IAV and PRRSV co-occurrence, which led to substantial losses in economic performance and production. Reduced growth, likely accumulated during the growing phase through lower average daily gain, may explain both lower average carcass weight and the percentage of top carcasses (Er et al., 2016). In addition, as discussed in (Cornelison et al., 2018; Saade et al., 2020), and as our study showed, the impact of IAV on production can be further appreciated as part of a respiratory disease complex challenge in modern pig production, as we observed with the drastic impact when together with PRRSV.

Lastly, beyond viral pathogens, we also evaluated the impact of *Lawsonia* and *Salmonella* on production performance metrics. Experimental studies have shown up to a 20% reduction in feed efficiency after inoculation with *Salmonella enterica* serovar Typhimurium (Alves da Cunha Valini et al., 2023). Enteric inflammation together with shedding induced by *Salmonella* has been attributed to its performance impact (Alves da Cunha Valini et al., 2023; Leite et al., 2025; Li et al., 2017). We observed that *Salmonella,* in combination with PRRSV or PRRSV 1-4-4 L1C.5, increased feed conversion by 0.10 (+ 3.91%) and 0.14 (+ 5.49), respectively. It is worth noting that PRRSV has also previously been shown to increase *Salmonella* shedding under field conditions (Beloeil et al., 2004). Although *Salmonella* alone did not significantly affect the production metrics we measured based upon the mixed linear model used, the average cost for positive groups was $2.48/pig (range: $0.59-$5.92/pig), when simply comparing positive to negative groups. It is important to note that the impact of *Salmonella* and all pathogens evaluated in this study was based solely on pathogen detection, not clinical signs. Thus, the effects of pathogens when attributed to clinical disease could be different, and possibly higher, than those estimated in this study. Similarly, while the impact of *Lawsonia* has been demonstrated under both clinical and subclinical conditions (Helm et al., 2026; Paradis et al., 2012), we observed an effect only in the exploratory analysis by comparing differences in the distribution of production metrics between positive and negative groups. Our comparison showed that groups (n=5) with a shedding level of 7 log_10_/gram (Ct ≤20) had higher mortality (median 6.60% vs 4.24%; p = 0.019) and a lower percentage of top carcasses (median 92.03% vs 94.06%, p=0.030) than PCR-negative groups. The cost of *Lawsonia* averaged $2.68/pig (range: $0.95-$5.25/pig) when utilizing these values of the descriptive analysis without fixed effects. This evaluation, however, must be interpreted with caution given the limited number of groups evaluated and more precise estimates of cost merit further investigation.

The multiple-pathogen occurrence we observed reflects the complex infection dynamics of growing pig farms in North America. Only 7 of the first 100 groups tested for all pathogens had a single pathogen detected, and the costs of co-detection could be more than additive. Thus, studies that examine the cost of disease only for a single infection likely underestimate the total impact on production performance (Boeters et al., 2023; Nathues et al., 2017; Osemeke et al., 2025). While co-infections were worse than single infections for all production metrics measured, the costs were pathogen dependent. We found significantly high levels of co-infections, which reflect the current infection-pressure challenges growing pig farms face and, importantly, capture the wide range of respiratory, systemic, and enteric pathogens that together help explain the carcass weight we found, which, until this study, had not been well established.

Our choice to use price and performance variability to estimate the cost of disease is important because disease-cost estimates are highly sensitive to market fluctuations and input assumptions (Boeters et al., 2023; Pfuderer et al., 2022). Regardless of possible variations, our cost projections showed that multiple pathogens in our high-health growing pig populations were always more costly than a single infection. We argue that co-occurrence better reflects field conditions, especially on farms that do not have a high-health status or are located in regions with intense disease pressure, and that costs are likely higher than what we found. Still, our projected per-head costs should be interpreted as conservative estimates for direct production. This is further supported by the production metrics of the groups evaluated, which experienced a median mortality of 5.60 %, which some estimates consider not severe (Gebhardt et al., 2020). The model employed intentionally focuses on variable costs and production performance and does not include broader indirect costs, such as additional labor, treatment logistics, or management disruption (Boeters et al., 2023). When we contrast our annualized economic assessment with studies that evaluated the cost of single pathogens, such as (Neumann et al., 2005) and (Holtkamp et al., 2013) reporting annual losses of $560 million and $664 million, respectively, and (Osemeke et al., 2025) estimating that PRRSV-related productivity losses increased to $819 million when compared with a scenario where there is no PRRSV infection in the U.S. population. Our maximum national estimate for PRRSV alone in growing pig populations was $814.3 million annually, which we attribute to new, more infectious strains that recently emerged, such as 1-4-4 L1C.5 (Rawal et al., 2023), as well as to economic model assumptions. However, our results are unique because they show that, on a per-head basis, pairwise infections are substantially more costly, suggesting that at the national level pairwise infection costs may be much higher than any single-pathogen cost given sufficient occurrence rates. These differences suggest that the economic effect in growing-pig farms is not fully captured when pathogens are evaluated individually, especially for co-occurrence involving PRRSV. Together, these findings show the importance of moving beyond benchmarking the cost of single pathogens alone, especially in growing pig farms, where co-infections may better explain the true economic burden of disease.

A limitation of our study was the limited sampling time points. Sampling was conducted twice for PRRSV, *Salmonella,* and *Lawsonia* at 8-10 weeks (midway through the grow-finish period) and 16-18 weeks (before first marketing). Increasing testing frequency could improve the precision and understanding of the impact based on when pathogens were introduced. However, our study aimed to examine production performance metrics that would be impacted either way, regardless of early or late introduction (Cezar et al., 2025; De Almeida et al., 2021; Pires et al., 2013). We acknowledge that testing before pigs are marketed cannot distinguish between early-nursery and late-finishing introductions; our estimates represent cumulative associations with disease rather than time-dependent performance assessments. We also acknowledge the limitation of the IFA used for PEDV, which may have a lower analytical sensitivity to determine prior pathogen exposure, however this was the only assay available at the time of this study (Diel et al., 2016). Further, this study was limited to pathogen detection and did not characterize clinical disease relative to each pathogen. Although we collected production performance data from 200 growing pig groups, we tested the first 100 groups for all pathogens. Thus, single- and multiple-pathogen analyses for *Lawsonia*, *Salmonella*, and PCV2 were based on 100 groups, *Lawsonia* on 52, while PRRSV and IAV were based on all 200 groups. Although the sample size was sufficient to detect a mortality difference based on PRRSV occurrence (45 positive and 45 negative groups), the number of positive groups for other pathogens was limited, and the balance between positive and negative groups was not within the range used in the sample size calculation to detect a 1% difference in mortality. This also includes the exploratory costs calculation for *Lawsonia*, *Salmonella*, and PCV2, which were calculated even though they were not significant in mixed models. Because this study used field survey data from multiple growers, and not all producers used the same electronic system to capture production metrics, we could not standardize them to a common age or fully adjust for all management differences. However, we do not believe this substantially affected the main conclusions, given the consistency of the observed production-loss patterns.

Another methodological limitation is that the ROVC model intentionally isolated direct productivity parameters, including weight, mortality, and feed usage. It does not account for the indirect costs of endemic disease, such as veterinary labor, therapeutic antimicrobial interventions, or producer operational impacts, nor potential changes in market conditions following changes in national swine inventory production levels (Boeters et al., 2023; Neumann et al., 2005). Additionally, because this study did not include farm-specific performance before pathogen introduction, it is limited to comparing positive and negative farm performance across farms and groups. It does not fully portray farm- or group-specific costs. Consequently, the financial penalties estimated by the simulations are likely conservative. It is also important to note that annual national cost estimates may be inaccurate because occurrence rates are derived from studies that were not entirely prevalence or incidence studies, and because costs may vary by region and production system. This highlights the need for more research into national occurrence rates in all states to determine an accurate annual cost. Additionally, national estimates of co-infection costs may be inaccurate because co-infection prevalence is not well understood at the national level. However, it is important to estimate these single and combined pathogen costs to better appreciate the true cost of pathogens in the U.S. population. These findings underscore the necessity for disease control strategies to adopt multi-pathogen approaches, as focusing solely on isolated single pathogens underestimates the health and economic impact of concurrent infections in the field (Cezar et al., 2026; Przyborowska et al., 2024).

## 5. Conclusion

This study demonstrated the widespread co-occurrence of multiple pathogens in wean to market pig populations and their significant impact on production performance and economic losses. PRRSV and IAV had the most consistent associations with higher mortality, reduced growth and carcass performance. The presence of multiple pathogens significantly affected all production performance metrics. PRRSV and IAV remained the primary economic burden at a per-head cost as single pathogens, averaging $4.56/pig (range: $2.32-$7.56/pig) and $5.06/pig (range: $1.91-$11.83/pig), respectively, and more than doubled the cost when they co-occurred to an average of $11.33/pig (range: $6.55-$19.02/pig). Similarly, PCV2 and PRRSV co-detection was associated with higher mortality and cost an average of $7.14/pig (range: $1.77-$20.53/pig), 57% more than PRRSV alone. We showed that the average annual national cost of IAV and PRRSV co-occurrence ($694.1 million) was 2.2 times that of PRRSV considered alone ($315.1 million). At the same time, we also provided the first annualized cost for the U.S. growing-pig population for PRRSV and *Salmonella*, averaging $287 million/year (range: $125-$484 million/year), and estimated that PCV2 and PRRSV cost an average of $356 million/year (range: $88 million-$1.02 billion/year). Overall, our study demonstrates the importance of considering pathogen co-occurrence in swine wean-to-market disease management. By quantifying the economic burden associated with individual and multiple pathogens, this study provides a foundation for evaluating strategies aimed at improving swine health, production performance, and economic outcomes.

## Acknowledgments

We acknowledge Dr. Gustavo Machado for his expertise shared during this investigation, as well as the support of Dr. Leticia Linhares and Dr. Giovani Trevisan at the Iowa State University Veterinary Diagnostic Laboratory for their help with sample submissions. We also thank Dr. Reid Philips for his expertise and insights on PRRSV evaluation. We also would like to thank Dr. Francisco Cabezon for the help and support in this research.

## CRediT authorship contribution statement

Roy Edler: Methodology, Validation, Formal analysis, Investigation, Data curation, Writing - Review & Editing, Project administration, Funding acquisition. Amanda Sponheim: Conceptualization, Methodology, Validation, Formal analysis, Investigation, Data curation, Writing — review & editing, Project administration, Funding acquisition. Karyn Havas: Conceptualization, Methodology, Data curation, Writing — review & editing, Project administration, Funding acquisition. Joel Nerem: Conceptualization, Methodology, Validation, Writing — review & editing, Funding acquisition. Lance Mulberry: Methodology, Validation, Formal analysis, Data curation, Writing — review & editing. Aaron Kavan: Conceptualization, Investigation, Writing — review & editing. Fernando L. Leite: Conceptualization, Methodology, Validation, Investigation, Resources, Writing — review & editing, Visualization, Supervision, Project administration, Funding acquisition.

## Data Availability

The authors confirm that the data supporting the findings of this study are available within the article and its supplementary materials. Raw data generated and/or analyzed during the current study are not publicly available due to restrictions imposed by the funding body. Still, they are available from the corresponding author upon reasonable request.

---

**Figure S1.**
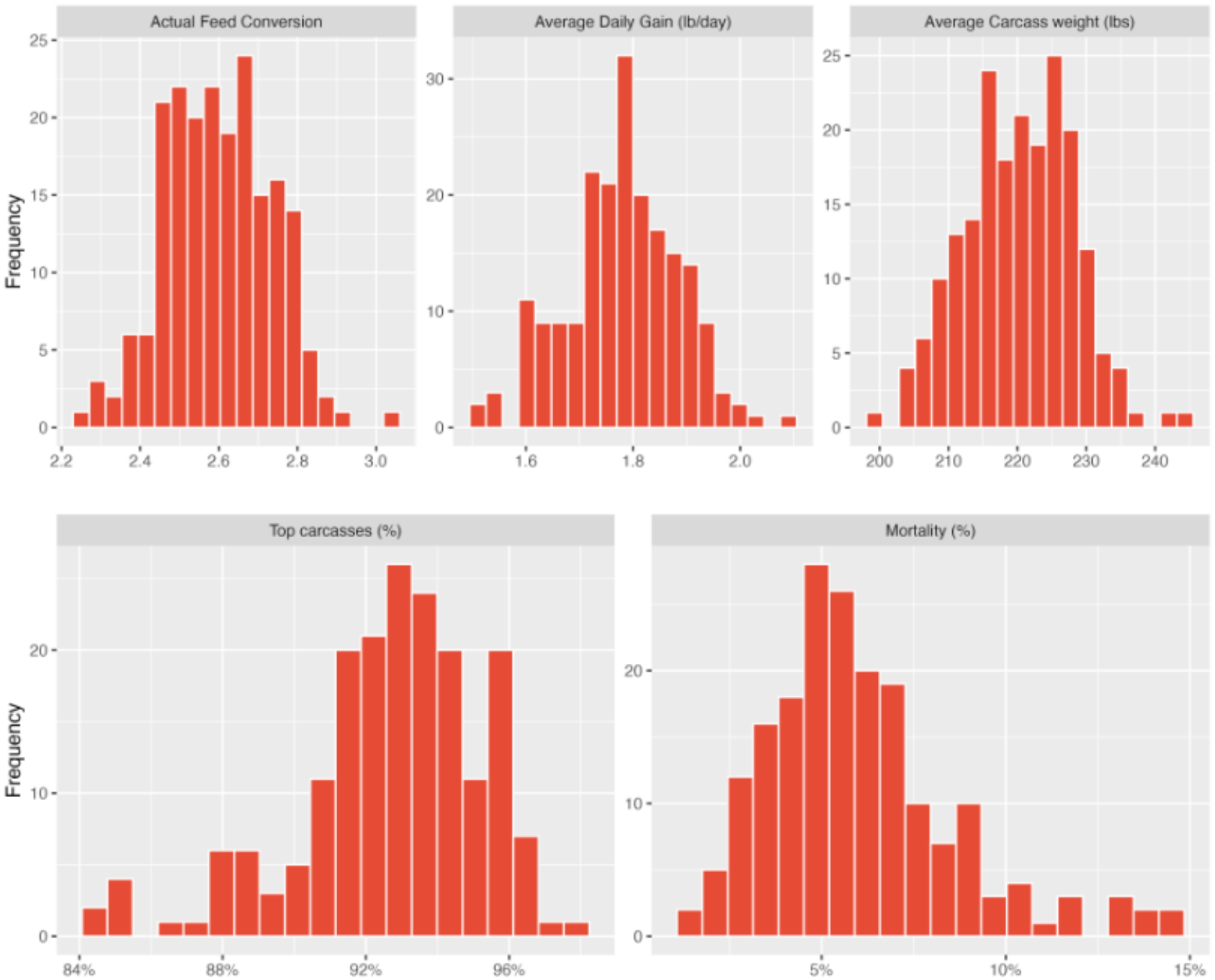
Distribution of production performance metrics of the enrolled growing pig groups. We collected average daily gain, feed conversion, and percentage mortality from placement to market. The percentage of the top carcass was calculated as the percentage of full-value carcasses. The average carcass weight was equal to the sum of the individual carcass weights divided by the number of pigs harvested. Carcass weight was taken after evisceration.

**Table S1.** ORF 5 classification of the 100 groups with at least one PRRSV wild-type strain into single- and multiple-strain classification.

| Classification | Groups | PRRSV strains |
|---|---|---|
| PRRSV 1-4-4 L1C.5 | 45 | 1-4-4 L1C.5 (n=45) |
| Single PRRSV wild-type strain | 41 | 1-10-4 L1C.5.35 (n=1); 1-12-2 L1H.18 (n=3); 1-12-4 L1H.18 (n=1); 1-2-4 L1C (n=1); 1-2-4 L1C.5 (n=4); 1-3-4 L1C.5 (n=1); 1-4-1 L1C (n=1); 1-4-1 L1C.3 (n=1); 1-4-2 L1C.5 (n=1); 1-4-4 L1C (n=9); 1-4-4 L1C.5.32 (n=9); 1-4-4 L1C.5.36 (n=1); 1-4-4 L1H (n=1); 1-6-4 L1A (n=1); 1-7-4 L1A (n=1); 1-7-4 L1A.54 (n=1); 1-7-4 L1C.5 (n=1); 1-8-2 L1H (n=2); 1-8-4 L1D (n=1) |
| Multiple PRRSV wild-type strains | 14 | 1-1-4 L1C.5, 1-3-4 L1C.5 (n=1); 1-10-4 L1A, 1-4-4 L1C.5 (n=1); 1-12-2 L1H, 1-4-4 L1C.5 (n=1); 1-2-4 L1C.2, 1-4-4 L1C.5 (n=1); 1-4-1 L1C.3, 1-4-2 L1C.3 (n=1); 1-4-1 L1C.3, 1-4-2 L1C.3, 1-6-4 L1A (n=1); 1-4-2 L1C.5, 1-4-4 L1C.5 (n=1); 1-4-2 L1C.5, 1-4-4 L1C.5, 1-8-4 L1H (n=1); 1-4-3 L1C, 1-4-4 L1C (n=1); 1-4-3 L1C.5, 1-4-4 L1C.5 (n=1); 1-4-4 L1C, 1-4-4 L1C.5 (n=1); 1-4-4 L1C, 1-6-2 L1A (n=1); 1-4-4 L1C.5, 1-6-4 L1A (n=1); 1-6-4 1C, 1-6-4 L1C (n=1) |

**Table S2.** Comparison of production performance between positive and negative wean to market groups of pigs for PRRSV, *Salmonella*, PCV2, IAV, and *Lawsonia intracellularis*. Weights are presented in kg and lb.

| Outcome | Positive groups |  | Negative groups |  | Difference<sup>a</sup> | P-value<sup>b</sup> |
|  | N | Median (IQR) | N | Median (IQR) |  |  |
|---|---|---|---|---|---|---|
| PRRSV |  |  |  |  |  |  |
| Average daily gain | 100 | 0.798 kg/day (0.757 kg/day –0.826 kg/day)<br>1.760 lb/day (1.670 lb/day–1.820 lb/day) | 100 | 0.821 kg/day (0.789 kg/day –0.862 kg/day)<br>1.810 lb/day (1.740 lb/day–1.900 lb/day) | −0.023kg/day<br>-0.050 lb | < 0.001 |
| Feed conversion | 100 | 2.615 (2.500–2.700) | 100 | 2.580 (2.498–2.680) | 0.035 | 0.495 |
| Mortality (%) | 93 | 6.20 (4.94–7.50) | 98 | 5.13 (3.88–6.68) | 1.07 | 0.001 |
| Top carcasses (%) | 93 | 92.38 (91.15–93.98) | 97 | 93.32 (91.89–95.22) | −0.94 | 0.002 |
| Average carcass weight | 99 | 99.06 kg (97.28 kg –101.52 kg)<br>218.40 lb (214.47 lb–223.81 lb) | 100 | 101.01 kg (97.93 kg –103.35 kg)<br>222.68 lb (215.89 lb–227.85 lb) | −1.94 kg - - 4.28 lb | 0.004 |
| *Salmonella* |  |  |  |  |  |  |
| Average daily gain | 68 | 0.807 kg/day (0.776 kg/day –0.831 kg/day)<br>1.780 lb/day (1.710 lb/day–1.832 lb/day) | 32 | 0.798 kg/day (0.771 kg/day –0.839 kg/day)<br>1.760 lb/day (1.700 lb/day–1.850 lb/day) | 0.009 kg/day<br>0.020 lb/day | 0.765 |
| Feed conversion | 68 | 2.605 (2.527–2.695) | 32 | 2.530 (2.458–2.670) | 0.075 | 0.050 |
| Mortality (%) | 66 | 5.23 (3.78–7.35) | 30 | 6.18 (4.77–7.67) | −0.95 | 0.118 |
| Top carcasses (%) | 67 | 93.08 (91.22–94.69) | 30 | 93.01 (91.57–93.65) | 0.07 | 0.428 |
| Average carcass weight | 68 | 99.48 kg (97.57 kg –101.56 kg)<br>219.32 lb (215.11 lb–223.89 lb) | 32 | 99.00 kg (97.24 kg –100.67 kg)<br>218.25 lb (214.38 lb–221.93 lb) | 0.49 kg<br>1.07 lb | 0.476 |
| PCV2 |  |  |  |  |  |  |
| Average daily gain | 73 | 0.807 kg/day (0.776 kg/day –0.835 kg/day)<br>1.780 lb/day (1.710 lb/day–1.840 lb/day) | 27 | 0.794 kg/day (0.776 kg/day –0.828 kg/day)<br>1.750 lb/day (1.710 lb/day–1.825 lb/day) | 0.014 kg/day<br>0.030 lb/day | 0.492 |
| Feed conversion | 73 | 2.600 (2.490–2.710) | 27 | 2.590 (2.515–2.655) | 0.010 | 0.437 |
| Mortality (%) | 70 | 5.28 (4.18–7.03) | 26 | 6.94 (4.61–7.78) | −1.66 | 0.151 |
| Top carcasses (%) | 71 | 93.20 (91.32–94.49) | 26 | 92.28 (91.57–94.15) | 0.92 | 0.619 |
| Average carcass weight | 73 | 99.06 kg (97.18 kg –100.60 kg)<br>218.40 lb (214.24 lb–221.78 lb) | 27 | 101.15 kg (98.51 kg –102.33 kg)<br>223.00 lb (217.18 lb–225.60 lb) | −2.09 kg<br>4.60 lb | 0.032 |
| IAV |  |  |  |  |  |  |
| Average daily gain | 169 | 0.803 kg/day (0.776 kg/day –0.835 kg/day)<br>1.770 lb/day (1.710 lb/day–1.840 lb/day) | 31 | 0.848 kg/day (0.819 kg/day –0.878 kg/day)<br>1.870 lb/day (1.805 lb/day–1.935 lb/day) | −0.045 kg/day<br>−0.100 lb/day | < 0.001 |
| Feed conversion | 169 | 2.600 (2.500–2.690) | 31 | 2.580 (2.475–2.740) | 0.020 | 0.854 |
| Mortality (%) | 160 | 5.84 (4.43–7.38) | 31 | 5.09 (4.00–5.79) | 0.75 | 0.027 |
| Top carcasses (%) | 160 | 92.92 (91.33–94.19) | 30 | 93.43 (92.58–94.65) | −0.51 | 0.059 |
| Average carcass weight | 168 | 99.81 kg (97.24 kg –102.33 kg)<br>220.05 lb (214.38 lb–225.60 lb) | 31 | 101.00 kg (99.42 kg –104.28 kg)<br>222.66 lb (219.19 lb–229.89 lb) | −1.18 kg<br>−2.61 lb | 0.010 |
| *Lawsonia*<sup>c</sup> |  |  |  |  |  |  |
| Average daily gain | 5 | 0.785 kg/day (0.744 kg/day –0.798 kg/day)<br>1.730 lb/day (1.640 lb/day–1.760 lb/day) | 27 | 0.807 kg/day (0.778 kg/day –0.855 kg/day)<br>1.780 lb/day (1.715 lb/day–1.885 lb/day) | −0.023 kg/day<br>−0.050 lb/day | 0.113 |
| Feed conversion | 5 | 2.670 (2.650–2.730) | 27 | 2.640 (2.560–2.710) | 0.030 | 0.640 |
| Mortality (%) | 5 | 6.60 (6.19–9.26) | 25 | 4.24 (3.14–5.56) | 2.36 | 0.019 |
| Top carcasses (%) | 5 | 92.03 (88.71–92.70) | 25 | 94.06 (92.30–95.43) | −2.03 | 0.030 |
| Average carcass weight | 5 | 97.30 kg (95.19 kg –100.51 kg)<br>214.50 lb (209.86 lb–221.59 lb) | 27 | 100.22 kg (97.67 kg –102.97 kg)<br>220.95 lb (215.34 lb–227.02 lb) | −2.93 kg<br>−6.45 lb | 0.177 |

<sup>a</sup> Positive median minus negative median.
<sup>b</sup> Wilcoxon rank-sum test.
<sup>c</sup> *Lawsonia intracellularis* PCR for the 52 groups without live vaccine and groups for which the vaccine brand was not available. Groups were classified as positive if at least one pooled fecal sample had a Ct ≤20, and as negative if they had negative PCR and Ct > 35.

**Table S3.** Co-occurrence of each pathogen pair: number (%) of groups positive for both pathogens, for only one, or for neither, among the groups tested for both.

| Co-occurrence | N | Both positive | One positive | Both negative |
|---|---|---|---|---|
| PRRSV 1-4-4 L1C.5 & *Salmonella* | 100 | 16 (16.0%) | 64 (64.0%) | 20 (20.0%) |
| IAV & PRRSV 1-4-4 L1C.5 | 200 | 44 (22.0%) | 126 (63.0%) | 30 (15.0%) |
| IAV & PCV2a | 100 | 12 (12.0%) | 76 (76.0%) | 12 (12.0%) |
| IAV & PRRSV | 200 | 96 (48.0%) | 77 (38.5%) | 27 (13.5%) |
| IAV & Multiple PRRSV wild-type strains | 200 | 14 (7.0%) | 155 (77.5%) | 31 (15.5%) |
| IAV & Single PRRSV wild-type strain | 200 | 38 (19.0%) | 134 (67.0%) | 28 (14.0%) |
| *Lawsonia* & PRRSV 1-4-4 L1C.5 | 52 | 4 (7.7%) | 29 (55.8%) | 19 (36.5%) |
| *Lawsonia* & PCV2 | 52 | 21 (40.4%) | 27 (51.9%) | 4 (7.7%) |
| *Lawsonia* & PCV2a | 52 | 5 (9.6%) | 22 (42.3%) | 25 (48.1%) |
| *Lawsonia* & PCV2d | 52 | 10 (19.2%) | 31 (59.6%) | 11 (21.2%) |
| *Lawsonia* & PRRSV | 52 | 11 (21.2%) | 27 (51.9%) | 14 (26.9%) |
| *Lawsonia* & Single PRRSV wild-type strain | 52 | 4 (7.7%) | 24 (46.2%) | 24 (46.2%) |
| *Lawsonia* & *Salmonella* | 52 | 17 (32.7%) | 29 (55.8%) | 6 (11.5%) |
| PCV2 & PRRSV 1-4-4 L1C.5 | 100 | 18 (18.0%) | 65 (65.0%) | 17 (17.0%) |
| PCV2 & PRRSV | 100 | 39 (39.0%) | 50 (50.0%) | 11 (11.0%) |
| PCV2 & Multiple PRRSV wild-type strains | 100 | 9 (9.0%) | 67 (67.0%) | 24 (24.0%) |
| PCV2 & Single PRRSV wild-type strain | 100 | 12 (12.0%) | 64 (64.0%) | 24 (24.0%) |
| PCV2 & *Salmonella* | 100 | 51 (51.0%) | 39 (39.0%) | 10 (10.0%) |
| PCV2d & PRRSV | 100 | 16 (16.0%) | 59 (59.0%) | 25 (25.0%) |
| PCV2d & *Salmonella* | 100 | 29 (29.0%) | 46 (46.0%) | 25 (25.0%) |
| PRRSV & *Salmonella* | 100 | 33 (33.0%) | 57 (57.0%) | 10 (10.0%) |
| Single PRRSV wild-type strain & *Salmonella* | 100 | 11 (11.0%) | 61 (61.0%) | 28 (28.0%) |
| IAV & *Lawsonia* | 52 | 18 (34.6%) | 29 (55.8%) | 5 (9.6%) |
| IAV & PCV2 | 100 | 62 (62.0%) | 35 (35.0%) | 3 (3.0%) |
| IAV & PCV2d | 100 | 30 (30.0%) | 62 (62.0%) | 8 (8.0%) |
| IAV & *Salmonella* | 100 | 56 (56.0%) | 42 (42.0%) | 2 (2.0%) |
| *Lawsonia* & Multiple PRRSV wild-type strains | 52 | 3 (5.8%) | 24 (46.2%) | 25 (48.1%) |
| PCV2a & PRRSV 1-4-4 L1C.5 | 100 | 3 (3.0%) | 36 (36.0%) | 61 (61.0%) |
| PCV2a & PRRSV | 100 | 9 (9.0%) | 51 (51.0%) | 40 (40.0%) |
| PCV2a & Multiple PRRSV wild-type strains | 100 | 3 (3.0%) | 20 (20.0%) | 77 (77.0%) |
| PCV2a & Single PRRSV wild-type strain | 100 | 3 (3.0%) | 23 (23.0%) | 74 (74.0%) |
| PCV2a & *Salmonella* | 100 | 8 (8.0%) | 66 (66.0%) | 26 (26.0%) |
| PCV2d & PRRSV 1-4-4 L1C.5 | 100 | 7 (7.0%) | 50 (50.0%) | 43 (43.0%) |
| PCV2d & Multiple PRRSV wild-type strains | 100 | 5 (5.0%) | 38 (38.0%) | 57 (57.0%) |
| PCV2d & Single PRRSV wild-type strain | 100 | 4 (4.0%) | 43 (43.0%) | 53 (53.0%) |
| Multiple PRRSV wild-type strains & *Salmonella* | 100 | 6 (6.0%) | 68 (68.0%) | 26 (26.0%) |

**Table S4.** Summary statistics of prices used in the economic model.

| **Item** | **Average** | **Standard deviation** | **Maximum** | **Minimum** |
|---|---|---|---|---|
| Carcass base price | \$76.15 | \$13.78 | \$116.95 | \$48.04 |
| Weaned pig procurement cost | \$42.04 | \$6.41 | \$65.01 | \$18.63 |
| Feed per ton | \$235.33 | \$43.05 | \$401.54 | \$73.81 |
| Corn/lb | \$0.08 | \$0.03 | \$0.181 | \$0.003 |
| Soybean meal/lb | \$0.20 | \$0.04 | \$0.343 | \$0.055 |
| Distillers dried grains with soluables/lb | \$0.08 | \$0.03 | \$0.180 | \$0.002 |
| All other ingredients and processing and delivery per ton | \$88.51 | \$4.04 | \$104.10 | \$73.35 |
| Feed cost per head (non FCR impacted pigs) | \$85.78 | \$17.44 | \$164.31 | \$23.66 |

## Section 1. Literature search description

We conducted a literature search to identify publications reporting pathogen occurrence in U.S. growing pig populations. We used PubMed/MEDLINE, CAB, Web of Science, Scopus, and Google Scholar. Search terms combined with growing-pig and occurrence terms. We used these searches to support single-pathogen occurrence data for economic analysis and combined them with the occurrences we identified. The search terms were grouped as follows: pathogen terms (PRRSV, porcine reproductive and respiratory syndrome, influenza A, IAV, SIV, swine influenza); population terms (swine, pig, grower, finisher, grow-finish, wean-to-finish, market pig); location terms (United States, U.S., USA, Midwest, and U.S. state names); and occurrence terms (prevalence, seroprevalence, positivity, detection, infection, incidence, herd prevalence, farm prevalence). The literature values were as follows IAV 90.6% (Corzo et al., 2013); PRRSV 14.7% (Serafini Poeta Silva et al., 2025), 66.7% (Musskopf et al., 2025) and 96% (Dion et al., 2026);

The references used are listed below.

### PRRSV

1. Dion, K., Linhares, D., Silva, G.S., Magalhães, E., Holtkamp, D., 2026. The impact of the timing of PRRSV and swine enteric coronaviruses introduction on wean-to-market productivity. Prev Vet Med 246, 106720. https://doi.org/10.1016/j.prevetmed.2025.106720
2. Musskopf, M., Peterson, T., Machado, I., Tran Pham Tien, T., Kirwa, E., Carnevale de Almeida Moraes, D., Cezar, G., Mil-Homens, M., Li, P., De Conti, E., Poeta Silva, A.P., Holtkamp, D.J., Linhares, D.C.L., Silva, G.S., 2025. Assessment of the Relationship Between Bioexclusion Practices Applied in Wean-to-Harvest Sites and PRRS Outbreaks. Vet Sci 12, 1000. https://doi.org/10.3390/vetsci12101000
3. Serafini Poeta Silva, A.P., Amorim Moura, C., Johansen, N., Moraes, D., Romero Nicolino, R., Magalhães, E.S., Rupasinghe, K., Jayaraman, S., Rademacher, C., Trevisan, G., Linhares, D.C.L., Silva, G.S., 2025. Associations between manure pumping out of the site and exposure to nearby manure applications with the incidence of porcine reproductive and respiratory syndrome virus and porcine epidemic diarrhea virus outbreaks in wean-to-market pig populations in the Midwestern United States. Front Vet Sci 12, 1595313. https://doi.org/10.3389/fvets.2025.1595313

### IAV

1. Corzo, C.A., Culhane, M., Juleen, K., Stigger-Rosser, E., Ducatez, M.F., Webby, R.J., Lowe, J.F., 2013. Active surveillance for influenza A virus among swine, midwestern United States, 2009-2011. Emerg Infect Dis 19, 954-60. https://doi.org/10.3201/eid1906.121637

**Table S5.** Distribution of PRRSV wild-type strains. Number and percentage of the 100 groups with at least one wild-type strain.

| PRRSV strain | Groups | % of groups |
|---|---|---|
| 1-4-4 L1C.5 | 53 | 53.0% |
| 1-4-4 L1C | 12 | 12.0% |
| 1-4-4 L1C.5.32 | 9 | 9.0% |
| 1-2-4 L1C.5 | 4 | 4.0% |
| 1-12-2 L1H.18 | 3 | 3.0% |
| 1-4-1 L1C.3 | 3 | 3.0% |
| 1-4-2 L1C.5 | 3 | 3.0% |
| 1-3-4 L1C.5 | 2 | 2.0% |
| 1-4-2 L1C.3 | 2 | 2.0% |
| 1-6-4 L1A | 3 | 3.0% |
| 1-8-2 L1H | 2 | 2.0% |
| 1-1-4 L1C.5 | 1 | 1.0% |
| 1-10-4 L1A | 1 | 1.0% |
| 1-10-4 L1C.5.35 | 1 | 1.0% |
| 1-12-2 L1H | 1 | 1.0% |
| 1-12-4 L1H.18 | 1 | 1.0% |
| 1-2-4 L1C | 1 | 1.0% |
| 1-2-4 L1C.2 | 1 | 1.0% |
| 1-4-1 L1C | 1 | 1.0% |
| 1-4-3 L1C | 1 | 1.0% |
| 1-4-3 L1C.5 | 1 | 1.0% |
| 1-4-4 L1C.5.36 | 1 | 1.0% |
| 1-4-4 L1H | 1 | 1.0% |
| 1-6-2 L1A | 1 | 1.0% |
| 1-6-4 1C | 1 | 1.0% |
| 1-6-4 L1C | 1 | 1.0% |
| 1-7-4 L1A | 1 | 1.0% |
| 1-7-4 L1A.54 | 1 | 1.0% |
| 1-7-4 L1C.5 | 1 | 1.0% |
| 1-8-4 L1D | 1 | 1.0% |
| 1-8-4 L1H | 1 | 1.0% |

**Table S6.** Regression estimates (β) of single- and multiple pathogen effects on production performance metrics for non-significant results (p > 0.05).

| Single pathogen |  |  |  |  | Pairwise pathogens |  |  |  |  |
| Pathogen | N<sup>a</sup> | Random intercepts<sup>b</sup> | β (95% CI) | P-value | Pathogen combination | N<sup>a</sup> | Random intercepts<sup>b</sup> | β (95% CI) | P-value |
|---|---|---|---|---|---|---|---|---|---|
| **Average daily gain (kg/day)** |  |  |  |  |  |  |  |  |  |
| *Lawsonia* | 52 | Sow farm | −0.008 (−0.034, 0.018) | 0.546 | *Lawsonia* & PRRSV | 25 | Site | −0.024 (−0.079, 0.031) | 0.374 |
| PCV2 | 100 | Sow farm | −0.001 (−0.023, 0.022) | 0.949 | PCV2 & PRRSV | 50 | Site | 0.009 (−0.016, 0.035) | 0.428 |
| PCV2a | 100 | Sow farm | −0.012 (−0.045, 0.020) | 0.451 | PCV2 & PRRSV 1-4-4 L1C.5 | 29 | None | −0.009 (−0.040, 0.021) | 0.532 |
| PCV2d | 100 | Sow farm | 0.004 (−0.018, 0.027) | 0.704 | PCV2 & *Salmonella* | 61 | Sow farm | −0.010 (−0.045, 0.024) | 0.551 |
| *Salmonella* | 100 | Sow farm | 0.001 (−0.018, 0.020) | 0.922 | PCV2d & PRRSV | 36 | None | −0.014 (−0.042, 0.014) | 0.304 |
| - | - | - | - | - | PCV2d & *Salmonella* | 48 | Sow farm | −0.015 (−0.045, 0.015) | 0.329 |
| - | - | - | - | - | PRRSV & *Salmonella* | 43 | Site | −0.018 (−0.047, 0.010) | 0.195 |
| - | - | - | - | - | PRRSV 1-4-4 L1C.5 & *Salmonella* | 26 | None | −0.017 (−0.053, 0.019) | 0.347 |
| **Feed conversion** |  |  |  |  |  |  |  |  |  |
| IAV | 200 | Sow farm | 0.007 (−0.041, 0.054) | 0.784 | IAV & PRRSV | 123 | Sow farm | 0.000 (−0.063, 0.062) | 0.994 |
| *Lawsonia* | 52 | None | 0.001 (−0.079, 0.081) | 0.986 | IAV & PRRSV 1-4-4 L1C.5 | 71 | Sow farm | 0.019 (−0.067, 0.106) | 0.657 |
| Multiple PRRSV wild-type strains | 200 | Sow farm | −0.007 (−0.078, 0.065) | 0.855 | *Lawsonia* & PRRSV | 25 | None | −0.077 (−0.250, 0.096) | 0.363 |
| PCV2 | 100 | Sow farm | −0.001 (−0.066, 0.065) | 0.988 | PCV2 & PRRSV | 50 | Sow farm | 0.062 (−0.038, 0.162) | 0.218 |
| PCV2a | 100 | Sow farm | 0.027 (−0.068, 0.122) | 0.575 | PCV2 & PRRSV 1-4-4 L1C.5 | 29 | None | 0.072 (−0.027, 0.171) | 0.149 |
| PCV2d | 100 | Sow farm | 0.011 (−0.055, 0.077) | 0.738 | PCV2 & *Salmonella* | 61 | None | 0.096 (−0.006, 0.197) | 0.065 |
| PRRSV | 200 | Sow farm | 0.002 (−0.034, 0.038) | 0.918 | PCV2d & PRRSV | 36 | None | 0.079 (−0.019, 0.176) | 0.111 |
| PRRSV 1-4-4 L1C.5 | 200 | Sow farm | 0.003 (−0.044, 0.049) | 0.907 | PCV2d & *Salmonella* | 48 | Sow farm | 0.045 (−0.038, 0.128) | 0.278 |
| *Salmonella* | 100 | Sow farm | 0.044 (−0.011, 0.099) | 0.117 | - | - | - | - | - |
| Single PRRSV wild-type strain | 200 | Sow farm | 0.004 (−0.041, 0.048) | 0.874 | - | - | - | - | - |
| Single pathogen |  |  |  |  | Pairwise pathogens |  |  |  |  |
| Pathogen | N<sup>a</sup> | Random intercepts<sup>b</sup> | β (95% CI) | P-value | Pathogen combination | N<sup>a</sup> | Random intercepts<sup>b</sup> | β (95% CI) | P-value |
| **Mortality (%)** |  |  |  |  |  |  |  |  |  |
| *Lawsonia* | 50 | None | 1.21 (−0.41, 2.83) | 0.138 | *Lawsonia* & PRRSV | 25 | None | 1.82 (−0.80, 4.44) | 0.163 |
| PCV2 | 96 | None | −0.76 (−2.01, 0.50) | 0.233 | PCV2 & PRRSV 1-4-4 L1C.5 | 29 | Sow farm | 1.72 (−0.18, 3.63) | 0.074 |
| PCV2a | 96 | Sow farm | −0.50 (−2.45, 1.46) | 0.614 | PCV2d & PRRSV | 35 | Site | 1.25 (−0.54, 3.04) | 0.136 |
| PCV2d | 96 | Sow farm | −0.11 (−1.48, 1.27) | 0.877 | PCV2d & *Salmonella* | 46 | None | −0.72 (−2.47, 1.03) | 0.411 |
| *Salmonella* | 96 | None | −0.96 (−2.16, 0.24) | 0.114 | PRRSV & *Salmonella* | 41 | None | −0.32 (−2.58, 1.94) | 0.775 |
| Single PRRSV wild-type strain | 191 | Sow farm | 0.76 (−0.17, 1.69) | 0.108 | PRRSV 1-4-4 L1C.5 & *Salmonella* | 26 | None | −0.59 (−3.26, 2.07) | 0.647 |
| **Top carcasses (%)** |  |  |  |  |  |  |  |  |  |
| IAV | 190 | None | −0.98 (−2.00, 0.04) | 0.059 | *Lawsonia* & PRRSV | 25 | None | −2.02 (−4.70, 0.65) | 0.130 |
| *Lawsonia* | 50 | None | −1.36 (−2.93, 0.20) | 0.086 | PCV2 & PRRSV | 48 | None | −1.54 (−3.33, 0.24) | 0.088 |
| PCV2 | 97 | None | 0.24 (−1.01, 1.49) | 0.707 | PCV2 & PRRSV 1-4-4 L1C.5 | 29 | None | −1.44 (−3.21, 0.33) | 0.106 |
| PCV2a | 97 | None | −0.15 (−1.87, 1.58) | 0.866 | PCV2d & PRRSV | 35 | None | −1.12 (−3.13, 0.89) | 0.263 |
| PCV2d | 97 | None | 0.32 (−0.93, 1.56) | 0.614 | PCV2d & *Salmonella* | 46 | None | 0.62 (−1.09, 2.33) | 0.467 |
| *Salmonella* | 97 | None | 0.60 (−0.60, 1.80) | 0.321 | PRRSV & *Salmonella* | 42 | None | −0.13 (−2.40, 2.14) | 0.907 |
| Single PRRSV wild-type strain | 190 | None | −0.62 (−1.57, 0.34) | 0.204 | PRRSV 1-4-4 L1C.5 & *Salmonella* | 26 | None | 0.36 (−2.24, 2.96) | 0.775 |
| **Average carcass weight (kg)** |  |  |  |  |  |  |  |  |  |
| *Lawsonia* | 52 | None | −1.49 (−3.38, 0.39) | 0.118 | *Lawsonia* & PRRSV | 25 | None | −2.68 (−7.10, 1.74) | 0.221 |
| PCV2 | 100 | Sow farm | −1.11 (−2.73, 0.52) | 0.179 | PCV2 & PRRSV | 50 | None | −1.93 (−4.28, 0.42) | 0.105 |
| PCV2a | 100 | Sow farm | −1.51 (−3.80, 0.78) | 0.192 | PCV2 & PRRSV 1-4-4 L1C.5 | 29 | None | −1.83 (−5.06, 1.40) | 0.254 |
| PCV2d | 100 | Sow farm | −0.70 (−2.31, 0.90) | 0.387 | PCV2 & *Salmonella* | 61 | Sow farm and site | −0.95 (−3.08, 1.18) | 0.372 |
| *Salmonella* | 100 | Sow farm and site | 0.55 (−0.75, 1.85) | 0.404 | PCV2d & PRRSV | 36 | None | −1.89 (−4.25, 0.47) | 0.113 |
| Single pathogen |  |  |  |  | Pairwise pathogens |  |  |  |  |
| Pathogen | N<sup>a</sup> | Random intercepts<sup>b</sup> | β (95% CI) | P-value | Pathogen combination | N<sup>a</sup> | Random intercepts<sup>b</sup> | β (95% CI) | P-value |
| Single PRRSV wild-type strain | 199 | Sow farm and site | −0.53 (−1.68, 0.63) | 0.369 | PCV2d & *Salmonella* | 48 | Site | −0.44 (−2.29, 1.41) | 0.632 |
| - | - | - | - | - | PRRSV & *Salmonella* | 43 | Sow farm | −0.34 (−2.03, 1.35) | 0.684 |
| - | - | - | - | - | PRRSV 1-4-4 L1C.5 & *Salmonella* | 26 | None | 0.41 (−1.87, 2.69) | 0.711 |

<sup>a</sup> Number of groups.
<sup>b</sup> Random intercepts kept in the model. Sow farm: sow farm of origin of the group. Site: is the farm location. None: No random intercept linear model was used.

